# Gas-Phase Cascade Rearrangement Enables Self-Reporting Photo-Cross-Linking with Alkyl Diazirines

**DOI:** 10.64898/2026.12.11.773248

**Authors:** Yida Jiang, Xinyuan Lu, Haocheng Lu, Xiaohui Zhang, Runtao Zhao, Chun Tang

**Affiliations:** Beijing National Laboratory for Molecular Sciences, College of Chemistry and Molecular Engineering, Peking University, Beijing 100871, China; State Key Laboratory of Natural and Biomimetic Drugs, School of Pharmaceutical Sciences, Peking University, Beijing 100191, China; Center for Quantitative Biology, Academy for Advanced Interdisciplinary Studies, Peking University, Beijing 100871, China

## Abstract

Photo-cross-linking coupled with mass spectrometry (PXL-MS) enables light-triggered, *on-demand* capture of transient protein conformations and interactions, with alkyl diazirine reagents most commonly used. However, owing to their promiscuous reactivity, residue-specific assignment remains elusive even for reagents carrying a single diazirine group, let alone homo-bifunctional bis-diazirines. Herein, we uncover a gas-phase cascade rearrangement of peptide adducts formed by the homo-bifunctional alkyl diazirine cross-linker BDG. Using tandem mass spectrometry and theoretical calculations, we show that side-chain cleavage at the modified sites yields a doubly charged bis-oxazolinium intermediate that undergoes intramolecular transannular nucleophilic attack and iminium elimination, to form a resonance-stabilized bicyclic *N*-oxonium cation (BDG-154(+)), a clean, background-free reporter ion. Comparisons across its structural analogs and homologs reveal that amide connectivity and bicyclic ring geometry govern the efficiency of this cascade. Moreover, coupling diagnostic reporter-ion filtering with stepped collision energy fragmentation preserves site-defining peptide fragments while virtually eliminating decoy matches, blank leakage, and structural mismatches for both purified protein and complex proteomic samples. Together, our findings establish a chemical platform that marries solution-phase stability with gas-phase self-reporting, advancing the sensitivity and reliability of PXL-MS.

## INTRODUCTION

Cross-linking coupled with mass spectrometry (XL-MS) is a powerful technique for capturing protein structures^1^, dynamics^2^, and interactions^3,4^. Conventional chemical cross-linking reagents react with specific protein residues in a spontaneous and generally slow manner^2,5^. By contrast, photoactivatable reagents allow for rapid, on-demand conjugation upon light irradiation^3,6^. Alkyl diazirines are among the most widely used photo-activated groups^7^, yet their promiscuous reactivity^8^ has historically complicated mass spectrometric analysis and prevented site-specific assignment. Our previous work established that alkyl diazirines preferentially react with polar residues^9^, and that the resulting adducts undergo intramolecular cyclization to yield characteristic fragment ions^10^, thereby narrowing the search space for the cross-linked peptides. Capitalizing on these insights, we developed BDG (*N*^1^,*N*^5^-bis((3-methyl-^3^*H*-diazirin-3-yl)methyl)glutaramide, Figure 1), a homo-bifunctional alkyl diazirine cross-linking reagent that enables true light-triggered reactivity.

**Figure 1.**
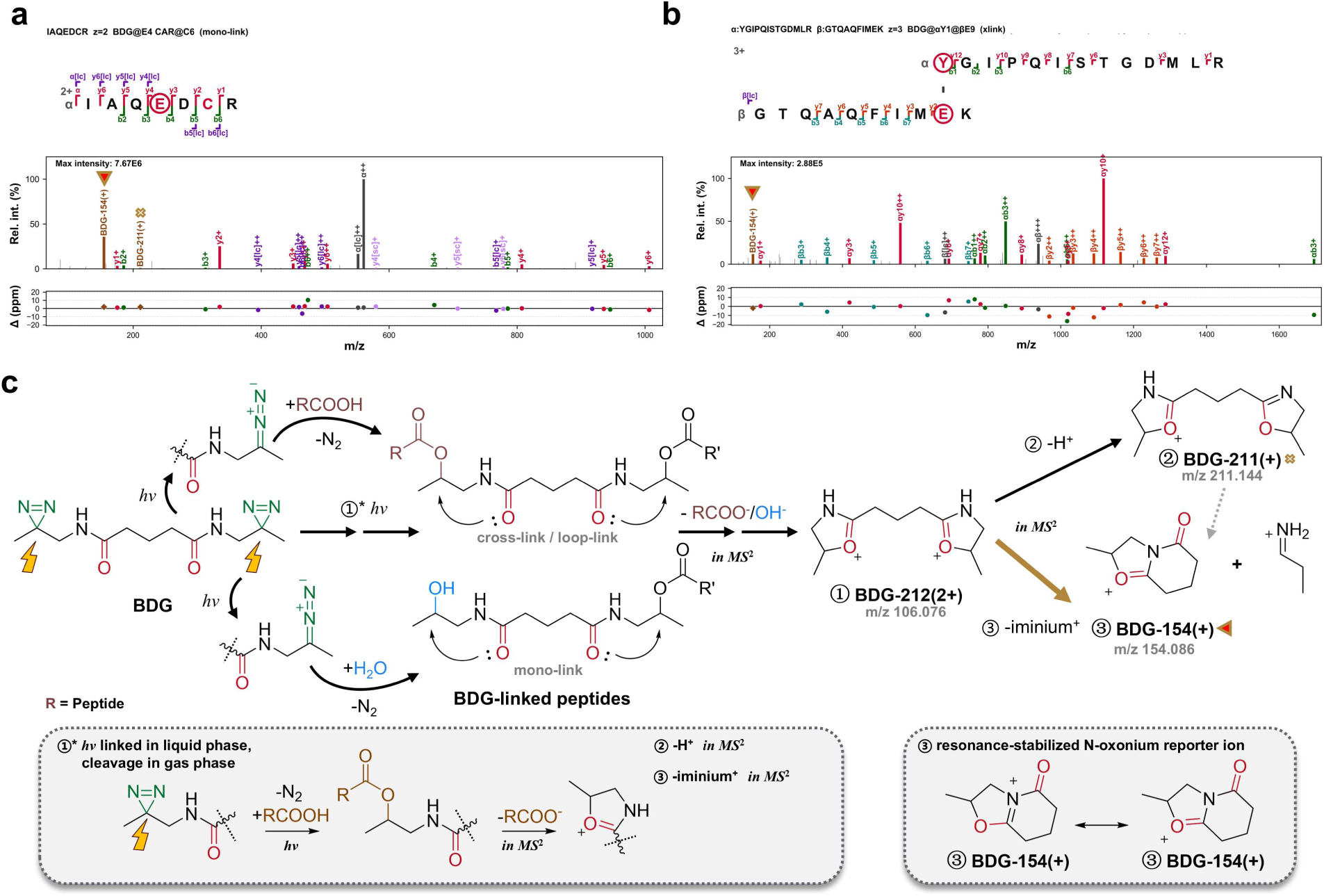
BDG-conjugated peptides produce unexpected reporter ions in HCD MS. (a, b) Example BDG mono- or cross-linked spectra containing characteristic reporter ions. Spectra were generated with SpectrumDrawer (https://github.com/Tanglab-PKU/SpectrumDrawer) based on pLink3 identifications. Each example consists of three rows: the sequence ladder of the matched peptides (α/β chains, cross-link site and *b*/*y* ion pairs), the MS^2^ spectrum (*b*/*y* and *b*/*y*[*lc*/*sc*] fragments and reporter ions), and the mass error of the fragment ions (Δ, ppm). (c) Mechanism for the fragmentation of the BDG-linked (cross- or loop-linked, top; mono-linked and solvent quenched, bottom) peptides. Activated by 365-nm light irradiation, BDG reacts with a polar residue (e.g., a Glu) through the diazo intermediate. Cleavage of both photo-reactive sites gives the doubly charged arm ion BDG-212(2+) (inset left). Loss of a proton in MS^2^ yields intact-arm reporter ions BDG-211(+), whereas loss of an iminium ion upon intramolecular ring closure yields BDG-154(+), a resonance-stabilized N-oxonium reporter ion (inset right).

Diagnostic reporter ions have played an important role in modern MS workflows by providing distinctive spectral signatures for modified peptides. Classic examples include isobaric labeling reagents for multiplexed quantification^11^, diagnostic ions for post-translational modifications^12^, and cleavable probes in activity-based protein profiling (ABPP)^13^. In XL-MS, reporter-ion-generating reagents, such as protein interaction reporter (PIR) cross-linkers, MS-cleavable cross-linkers, and real-time cross-linked peptide identification strategies^14,15,16,17^, have facilitated cross-linking site identification upon preferential pre-designed cleavage. However, the PIR approach relies on specifically engineered labile bonds. Harnessing reporter ions implicitly built in a chemically robust cross-linker would offer a fundamentally distinct strategy.

Here we report an intrinsic diagnostic reporter ion—a resonance-stabilized [5,6]-bicyclic cation—generated via a gas-phase cascade rearrangement of BDG-modified peptides. Remarkably, structurally analogous homo-bifunctional photo-cross-linkers fail to undergo this rearrangement, underscoring stringent geometric and structural requirements. Furthermore, this BDG-derived reporter ion is free from endogenous background interference, and applying it as a diagnostic filter virtually eliminates false positives and blank leakage in both purified protein and complex proteomic samples, markedly improving identification confidence. Together, our findings establish a general strategy for enhancing the sensitivity and reliability of photo-cross-linking mass spectrometry.

## RESULTS

### Discovery of an unexpected reporter ion from BDG-conjugated peptides

To investigate the gas-phase fragmentation behavior of BDG-cross-linked peptides, we analyzed protein samples using liquid chromatography–tandem mass spectrometry (LC–MS/MS) with higher-energy collisional dissociation (HCD)^18^. Based on our previously established intramolecular cyclization mechanism of alkyl diazirine adducts^10^, cleavage at either end of BDG was expected to yield a bis-oxazolinium species at *m/z* 211.144 (BDG-211(+)). Indeed, BDG-211(+) was detectable in a subset of spectra (Figure 1a), but its relative abundance was consistently low or absent (Figure 1b). Moreover, BDG-211(+) was also observed in uncross-linked samples, likely from isobaric Ile/Leu-Pro *b*_2_^+^ fragment ions (C_11_H_19_N_2_O_2_^+^, theoretical *m/z* 211.144), compromising its reliability as a diagnostic marker.

Strikingly, for both mono-linked (Figure 1a) and cross-linked (Figure 1b) peptide spectra, we consistently observed a fragment ion at *m/z* 154.086 (BDG-154(+)). Notably, BDG-154(+) appeared in a clean, low-mass region, free from interfering endogenous peptide-derived ions. The mass difference between the doubly charged bis-oxazolinium precursor (BDG-212(2+), calculated *m/z* 106.076) or BDG-211(+) and BDG-154(+) likely arises from the loss of a C_3_H_8_N^+^ iminium ion (58.066 Da) or neutral C_3_H_7_N (57.058 Da), suggesting that the nascent five-membered oxazolinium intermediate is labile under HCD conditions and rapidly undergoes a previously unrecognized gas-phase rearrangement.

To rule out the possibility that BDG-154(+) arises directly from the cleavage at the internal amide bonds, a pathway that, if prevalent, would also occur in conventional NHS-ester cross-linkers (e.g., DSS or BS3, known as non-cleavable cross-linkers), we searched the *E. coli* lysate BDG dataset using pLink3^19^ under two distinct cleavage-site definitions (Figure S1). We compared cleavage at the photo-reactive diazirine site (PXL cleavage, defined by long-chain/short-chain mass shifts lc/sc = 210.137/0.000 Da) against cleavage at the internal linker amide bond (amide cleavage, lc/sc = 170.106/40.031 Da, summing to 210.137 Da). At 1% and 5% false discovery rate (FDR) thresholds, the amide *b*/*y* definition not only yielded fewer peptide-spectrum matches (PSMs; *n* = 2,181 vs. 2,346 at 1% FDR, and *n* = 2,493 vs. 2,672 at 5% FDR), but also exhibited a markedly lower frequency of diagnostic cleavage-associated fragment ions per PSM (*p* < 0.001). The results confirm that internal amide-bond cleavage is at most a secondary pathway, whereas neighboring-group-assisted cyclization and cleavage at the photo-reactive site represent the primary fragmentation process intrinsically built in the alkyl-diazirine based homo-bifunctional photo-cross-linkers.

### Comparative evaluation of gas-phase products across diazirine cross-linkers

To determine whether the generation of a background-free, low-mass reporter ion is a general feature of diazirine-containing reagents, we systematically evaluated a panel of previously reported photo-cross-linkers—including DCD (*N*^1^,*N*^8^-bis(2-(3-methyl-^3^*H*-diazirin-3-yl)ethyl)octanediamide), DCDS (*N*^1^,*N*^5^-bis(2-(3-methyl-^3^*H*-diazirin-3-yl)ethyl)glutaramide), and EBDA (*N*,*N*′-(ethane-1,2-diyl)bis(3-(3-methyl-^3^*H*-diazirin-3-yl)propanamide)), as well as SDA (succinimidyl 4,4′-azipentanoate).

We first examined DCD, a recently reported homo-bifunctional diazirine cross-linking reagent^20^. For *E. coli* lysate, DCD-cross-linked peptides predominantly yielded the intact primary cyclization ion DCD-281(+) (*m/z* 281.222), whereas the smaller secondary ion DCD-210(+) (*m/z* 210.149) was only detected at low intensity (Figure 2a; representative MS^2^ spectra in Figure S2).

**Figure 2.**
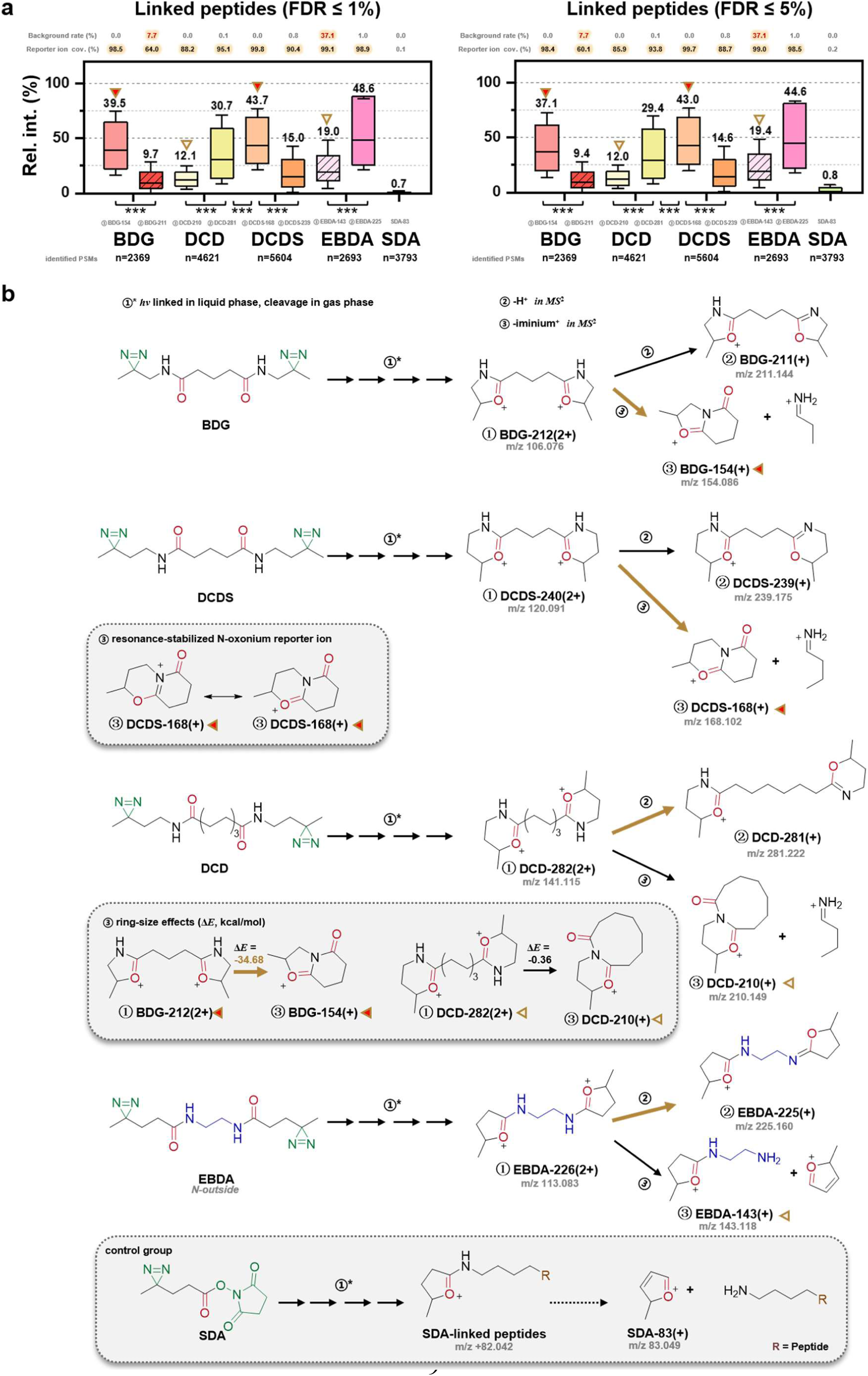
The architecture of homo-bifunctional photo-cross-linking reagents determines the dominant gas-phase fragmentation pathway. (a) Box plots comparing the relative intensities (reporter-ion intensity normalized to the base peak in each spectrum; boxes indicate interquartile ranges, horizontal lines and numerical values above boxes indicate medians, and whiskers denote 1 SD) of potential reporter ions identified by pLink3 in photo-cross-linked *E. coli* lysates at 1% (left) and 5% (right) spectrum-level FDR (*m/z* tolerance, 20 ppm). Upper rows report the occurrence frequency (fraction of spectra containing the specified ion) in uncross-linked control lysates (Background rate, %) and in cross-linked PSMs (Reporter ion cov., %). Hatched bars denote reporter ions with substantial endogenous background (BDG-211(+), 7.7%; EBDA-143(+), 37.1%), whereas SDA-83(+) was used as a negative control. \*\*\**p* < 0.001 (Welch’s two-sample *t*-test). (b) Gas-phase fragmentation pathways of the four homo-bifunctional photo-cross-linkers (BDG, DCDS, DCD, and EBDA) alongside the hetero-bifunctional control SDA. Alkyl diazirines are photo-activated at 365 nm and insert predominantly into polar amino acid residues (①*). Gas-phase cleavage at both photo-reactive sites yields doubly charged bis-oxazolinium (BDG) or bis-oxazinium (DCDS, DCD) ions (①). Subsequent proton loss produces singly charged intact-arm ions (②), whereas transannular nucleophilic cyclization and iminium ion elimination generate bicyclic reporter ions (③). Insets illustrate the resonance-stabilized *N*-oxonium structure of DCDS-168(+) (top inset) and the ring-size energetics (Δ*E*, kcal/mol) favoring [5,6]-bicyclic BDG-154(+) over nine-membered DCD-210(+) (middle inset). Inverted amide connectivity in EBDA prevents bicyclic fusion, while hetero-bifunctional SDA (bottom inset) remains peptide-tethered and yields negligible free SDA-83(+).

DCD suffered from poor aqueous solubility, limiting its practical use in biological cross-linking. Its three-carbon-shorter analog, DCDS, exhibited improved solubility and generated both the primary cyclization ion DCDS-239(+) (*m/z* 239.175) and a more prominent secondary fragment DCDS-168(+) (*m/z* 168.102, Figure 2a; Figure S2), which likely arises from a secondary rearrangement analogous to that of BDG. Nevertheless, DCDS-168(+) displayed a weaker dominance over its primary precursor ion DCDS-239(+) than BDG-154(+) did over BDG-211(+) (Figure 2a), which is also the case under alternative statistical evaluation (Figure S3).

We next evaluated EBDA, another recently reported homo-bifunctional diazirine cross-linking reagent^21^. EBDA-modified peptides fragmented mainly into the intact linker-derived ion EBDA-225(+) (*m/z* 225.160), while the smaller EBDA-143(+) ion (*m/z* 143.118) occurred at relatively low abundance (Figure 2a). Crucially, EBDA-143(+) suffered from severe endogenous interference, appearing in 37.1% of all MS^2^ spectra in control lysate without the cross-linking reagents (Figure 2a, hatched bars), which likely corresponds to isobaric immonium ion of acetylated lysine (C_7_H_15_N_2_O^+^, *m/z* 143.118)^22^.

As a negative control, the hetero-bifunctional cross-linker SDA, carrying NHS-ester group on one end and alkyl diazirine on the other, produced barely detectable levels of reporter ionic species with *m/z* 83.049, SDA-83(+) (Figure 2a). Together, quantitative comparisons at both 1% and 5% spectrum-level FDR demonstrate that BDG uniquely combines high aqueous solubility, low endogenous background, and efficient conversion into a single dominant reporter ion BDG-154(+), which motivated us for a more detailed mechanistic investigation.

### Thermodynamic and kinetic basis of the gas-phase cascade rearrangement

To understand the physical principle governing the formation of BDG-154(+) reporter ion, we examined the stepwise fragmentation mechanism of cross-linked peptides. Following photo-cross-linking (Figure 1c, inset left), gas-phase cleavage at both diazirine-modified sites via neighboring amide oxygen attack generates the symmetric, doubly charged bis-oxazolinium intermediate BDG-212(2+) (denoted as pathway ①). Subsequently, proton loss yields the singly charged bis-oxazolinium ion BDG-211(+) (*m/z* 211.144, pathway ②). Alternatively, intramolecular transannular nucleophilic attack by one oxazolinium nitrogen across the glutaryl spacer initiates ring opening and expels a protonated iminium group (C_3_H_8_N^+^, *m/z* 58.066), yielding the [5,6]-bicyclic cation BDG-154(+) (*m/z* 154.086, pathway ③). Crucially, BDG-154(+) is a resonance-stabilized bicyclic ion in which the charge is delocalized between the bridgehead nitrogen and endocyclic oxygen (Figure 1c, inset right).

Gas-phase electronic energy calculations using density functional theory (DFT) quantitatively explain why pathway ③ proceeds efficiently for BDG and DCDS but is less favorable for DCD and EBDA (Table S1 and Figure S4a). Starting from the doubly charged bis-oxazolinium (BDG) and bis-oxazinium (DCDS) intermediates, conversion via pathway ③ is strongly exergonic for both, which close low-strain six-membered lactam rings and form [5,6]- and [6,6]-fused bicyclics, respectively. By contrast, pathway ③ is nearly thermoneutral for DCD, owing to the formation of a nine-membered ring, and only weakly exergonic for EBDA. Although pathway ② is exergonic for all four cross-links, the doubly charged intermediate BDG-212(2+) experiences substantial intramolecular Coulombic repulsion, and its fragmentation into BDG-154(+) and iminium ion relieves the repulsion and renders pathway ③ more favored. Conversely, once a proton is lost, leaving a single positive charge, pathway ③ becomes endergonic for all four cross-links. Nevertheless, reaction-coordinate mapping for BDG-212(2+) reveals that spiro-cyclization and ring-opening to an acyl-oxonium intermediate are stabilized by amide-bond conjugation, facilitating the departure of the iminium ion (Figure S4b).

Targeted MS^3^ experiments provided direct experimental verification for this cascade rearrangement. When BDG-211(+) (*m/z* 211.144) and DCDS-239(+) (*m/z* 239.175) were isolated as MS^2^ precursor ions and subjected to MS^3^ HCD fragmentation, they generated BDG-154(+) (*m/z* 154.086; 6.5% hit rate) and DCDS-168(+) (*m/z* 168.102; 32.3% hit rate), respectively. Notably, this fragmentation was strictly unidirectional: MS^3^ activation of the reporter ions produced secondary fragments (such as BDG-126(+) at *m/z* 126.091 and DCDS-98(+)/DCDS-86(+) at *m/z* 98.060/86.060) but not the other way around, with negligible background in untreated control samples (Figure S5). Collectively, computational and MS^3^ results demonstrate how primary oxazolinium closure, charge-separation, and resonance stabilization act in concert to transform a BDG-conjugated peptide into the BDG-154(+) reporter ion.

### Linker length determines reporter ion formation and pathway preference

Because pathway ③ forms fused rings involving the central arm within the symmetric glutaramide architecture, its cyclization efficiency must depend on its length. Specifically, shortening or lengthening the methylene chain alters the ring size and transition-state geometry of the transannular cyclization, thereby shifting the pathway between ② and ③. To test this hypothesis and to corroborate the cascade rearrangement mechanism, we synthesized two homologs of parent BDG (containing three central methylenes, here denoted BD3), BD2 (containing two methylenes), and BD4 (containing four methylenes) (Figure 3). These photo-cross-linking reagents differ by the number of methylene units in the central arm, which were evaluated on *E. coli* lysates under identical cross-linking and LC–MS/MS acquisition conditions.

**Figure 3.**
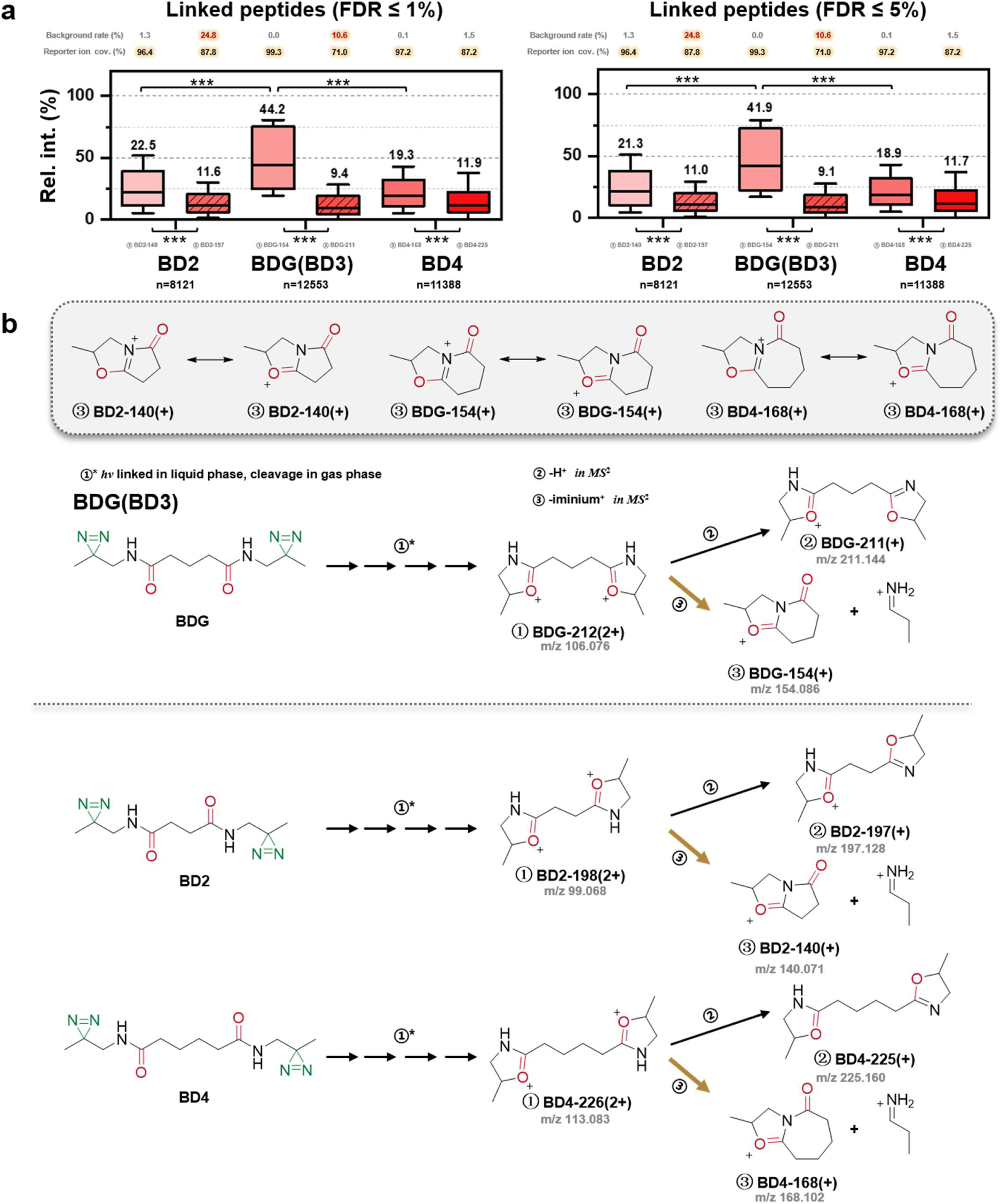
Relationship between linker length and reporter-ion formation in BDG homologs. (a) Box plots comparing the relative intensities (reporter-ion intensity normalized to the base peak in each spectrum; boxes indicate interquartile ranges, horizontal lines and numerical values above boxes denote medians, and whiskers represent 1 SD) of candidate reporter ions identified in photo-cross-linked *E. coli* lysates at 1% (left) and 5% (right) spectrum-level FDR (*m/z* tolerance, 20 ppm). Upper rows report the occurrence frequency (fraction of spectra containing the specified ion) in uncross-linked control lysates and in cross-linked PSMs. Hatched bars denote reporter ions with substantial endogenous background. \*\*\**p* < 0.001 (Welch’s two-sample *t*-test). (b) Resonance structures of the cyclized reporter ions (top inset) and stepwise gas-phase fragmentation pathways of BDG(BD3) and its homologs BD2 and BD4. Following photo-activation at 365 nm (①*), cleavage at both photo-reactive sites generates doubly charged bis-oxazolinium ions. Subsequent proton loss yields singly charged intact-arm ions, whereas transannular ring closure and iminium ion elimination produce cyclized bicyclic reporter ions.

Quantitative comparison for the cross-linked peptides confirmed that reporter-ion generation is tuned to the three-methylene spacer of BDG (Figure 3a). At 1% spectrum-level FDR, the reporter ion of BDG (BDG-154(+), *m/z* 154.086) had a median relative intensity of 44.2% with 99.3% coverage across cross-linked spectra, about double that of BD2-140(+) (*m/z* 140.071; 22.5% relative intensity) and BD4-168(+) (*m/z* 168.102; 19.3% relative intensity) (Welch’s two-sample *t*-test; Figure 3a). A virtually identical trend held at 5% FDR, as well as under alternative statistical evaluations (Figure S6).

Ring-size effect at the intramolecular cyclization step accounts for this divergence (Figure 3b, top). BDG-154(+) is a [5,6]-fused bicyclic scaffold that balances minimal ring strain^23^ and conformational entropy^24^. In contrast, BD2-140(+) requires closing a strained [5,5]-fused bicyclic scaffold, whereas BD4-168(+) involves the formation of an entropically penalized seven-membered ring in a [5,7]-fused bicyclic scaffold, thus diminishing the preference for pathway ③ in both cases^25^. Notably, the pathway ② ion of BD2 (BD2-197(+)) exhibits a high background rate (24.8%), which further underscores the unique combination of signal dominance and spectral purity offered by BDG-154(+).

The critical role of fused-ring geometry is also evidenced by comparing BDG with other diazirine cross-linkers (Figure 2b). Although BD4-168(+) and DCDS-168(+) share identical molecular formula and mass (*m/z* 168.102), DCDS-168(+) assembles a more energetically favorable [6,6]-fused bicyclic scaffold stabilized by *N*-oxonium resonance (Figure 2b, second row and inset). This geometric advantage explains why DCDS exhibits higher secondary cyclization efficiency (Figure 2a). Conversely, the six-methylene spacer of DCD incurs an entropic penalty for nine-membered ring closure, therefore arresting fragmentation at the intact primary cyclization product DCD-281(+) (Figure 2b, third row and inset). Amide connectivity is equally important, as illustrated by EBDA, whose inverted amide orientation places the nitrogen exocyclic upon primary carbonyl-oxygen cyclization (EBDA-226(2+), Figure 2b, fourth row). Lacking an endocyclic nitrogen positioned for transannular ring fusion, EBDA favors simple deprotonation to EBDA-225(+) over amide cleavage, yielding the non-fused, poorly stabilized monocyclic oxonium ion EBDA-143(+) (which is further obscured by endogenous background, Figure 2a). Together, symmetric glutaramide with endocyclic amide represents an optimal architecture for reporter-ion generation of homo-bifunctional alkyl diazirines.

### Reporter-ion-assisted identification in photo-cross-linking mass spectrometry

Beyond confirming that covalent modification has occurred, diagnostic reporter ions can increase confidence in cross-linking site identification. When we subtracted the occurrence frequency of each reporter ion in decoy spectra from that in target spectra, background-free reporter ions were markedly enriched in the true target matches. For example, at 1% FDR BDG-154(+) appeared 29.2% more frequently in target than in decoy spectra. Since conventional cross-link search engines such as pLink2^19^ do not search for or explicitly score reporter ions, incorporating reporter-ion filtering in post-search analysis, and ultimately in search-engine scoring algorithms, offers a convenient route to improving identification accuracy.

In *E. coli* whole-cell lysates, filtering MS^2^ spectra for background-free reporter ions (BDG-154(+), DCDS-168(+), or EBDA-225(+); 20 ppm mass tolerance) markedly suppressed error metrics across all pLink3 score thresholds (Figure 4a). We evaluated two complementary error indicators: the *decoy rate* (ratio of decoy to target matches)^26,27^ and *blank leakage* (falsely assigned mono-, loop-, or cross-links in control samples normalized to cross-linked sample). Filtering with BDG-154(+), DCDS-168(+), or EBDA-225(+) decreased both decoy rates and blank leakage down to the baseline level even at permissive score thresholds (Figure 4a). This post-search analysis is akin to the quality control procedure of the established DSSO doublet criterion^28,29^ and the SDA side-chain fragmentation fingerprinting (sFFP)^10^, but offers a superb filtering effect. Critically, whereas DSSO-doublet and SDA-sFFP filtering discarded over half of the identifications at 5% FDR (*n*_5%_, dropping from 2,818 to 878 for DSSO and from 4,440 to 2,075 for SDA), BDG-154(+) and DCDS-168(+) preserved 94% (2,609 of 2,777) and 97% (5,434 of 5,627) of cross-linked PSMs, respectively (Figure 4a). By contrast, not every fragment ion is suitable as a spectral filter: because BDG-211(+) and EBDA-143(+) overlap with endogenous background ions, filtering with them removed substantially more valid identifications (reducing BDG PSMs from 2,777 to 1,671) and elevated blank leakage at low-to-moderate score thresholds (Figure 4a).

**Figure 4.**
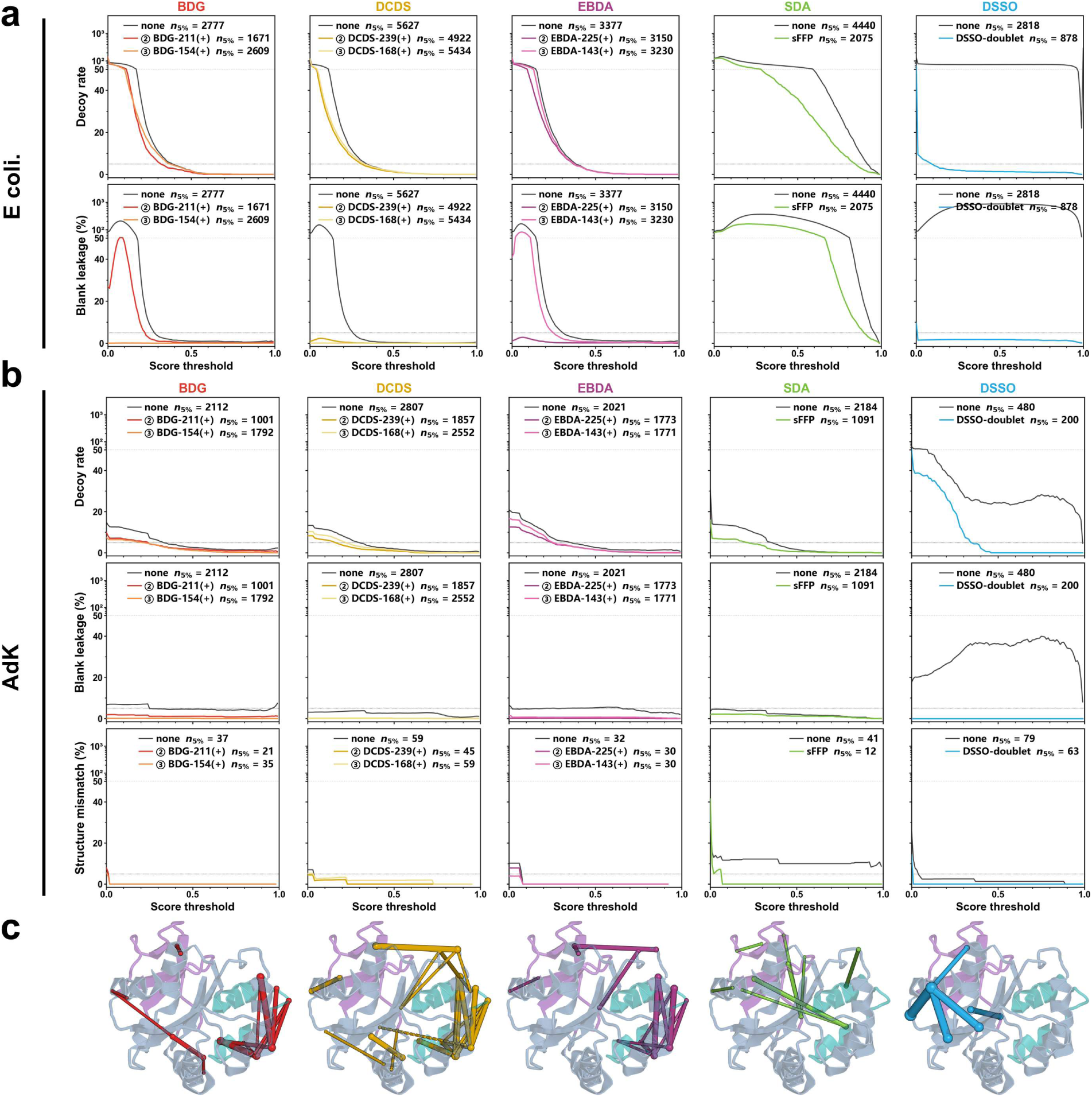
Reporter-ion filtering reduces error rates while preserving structural coverage in photo-cross-linking MS. (a, b) Identification error metrics for photo-cross-linked *E. coli* lysates (a) and purified adenylate kinase (AdK, PDB: 1AKE; b) before (black) and after (colored) MS^2^ filtering (20 ppm mass tolerance) by candidate reporter ions; the SDA sFFP simplified model or the DSSO doublet criterion was used to increase pLink3 score thresholds (*x*-axis). Three error indicators (*y*-axis) were evaluated: *decoy rate* (ratio of decoy to target identifications), *blank leakage* (mono-, loop-, and cross-link identifications in uncross-linked control samples divided by those in the cross-linked sample), and *structure mismatch* (percentage of unique cross-linked residue pairs on AdK with calculated Cα–Cα distances exceeding 25 Å, PDB: 1AKE). Horizontal dashed lines indicate the 5% error threshold; *n*_5%_ denotes the number of cross-linked CSMs retained at the 5% spectrum-level FDR cut of the unfiltered dataset (Table S2, sheet S2D). (c) Structural mapping of filtered cross-links (5% FDR) onto AdK structure for BDG-154(+) (red), DCDS-168(+) (magenta), EBDA-225(+) (yellow), SDA sFFP (green), and DSSO-doublet (blue). AdK domains are colored as follows: core domain (residues 1–29, 60–121, 160–214; gray), AMP-binding domain (residues 30–59; cyan), and ATP-binding domain (residues 122–159; violet).

This reporter-ion filtering strategy proved equally effective on a purified model protein of known structure, adenylate kinase (AdK), on which we could additionally assess the structure mismatch rate (the fraction of computed Cα–Cα distance for the identified cross-links exceeding a cutoff of 25 Å^30^; Figure 4b). Across AdK datasets, filtering with BDG-154(+), DCDS-168(+), or EBDA-225(+) consistently reduced decoy rates, blank leakage, and structure mismatch rates while retaining nearly all unique cross-linked residue pairs (*n*_5%_ = 35/37, 59/59, and 30/32, respectively; Figure 4b and Table S2). Mapping the filtered cross-links onto AdK crystal structure (PDB: 1AKE^31^; Figure 4c) revealed that BDG, DCDS, and EBDA offer structurally consistent cross-links broadly spanning the core, AMP-, and ATP-binding domains of the protein, with DCDS providing particularly dense structural coverage. By contrast, SDA and DSSO— whose NHS-ester groups react primarily with lysine amines—displayed distinct, amine-biased distributions (Figure 4c). Together, the results demonstrate that incorporation of reporter-ion filtering allows photo-cross-linking to feature both extensive structural coverage and high-confidence, low-error identifications.

### HCD collision energy modulates backbone cleavage and reporter-ion formation

Because the gas-phase cascade rearrangement (pathway ③) must overcome an activation energy barrier during higher-energy collisional dissociation (HCD), the collision energy regime would modulate the conversion rate to BDG-154(+) and DCDS-168(+). In tandem mass spectrometry, stepped collision energy (SCE) is used over fixed normalized collision energy (NCE) to balance dissociation across chemical bonds with distinct labile thresholds^32^. Unlike pre-designed cleavable cross-linkers (such as DSSO)^15,28,33,34^, where low-energy linker cleavage typically precedes amide backbone fragmentation, gas-phase cleavage of diazirine photo-cross-linker occurs competitively and non-sequentially alongside peptide backbone fragmentation^10^. We therefore systematically compared two stepped regimes (SCE 20–30–40 and SCE 21–27–33) against three fixed settings (NCE 20, NCE 30, and NCE 40) for AdK cross-linking.

To define optimal acquisition parameters, we evaluated four complementary metrics (Figure 5): overall backbone *b*/*y* ion coverage (for peptide-level identification), the fraction of cross-linker-retaining *b*/*y*[*lc*/*sc*] sites (for unambiguous modification-site localization), and both the in-spectrum relative intensity and occurrence frequency of the diagnostic reporter ions (for spectral filtering). Overall backbone *b*/*y* coverage remained largely invariant across the energy settings (47–61% across all cross-linkers; Figure 5, upper left). By contrast, *b*/*y*[*lc*/*sc*] fragments—peptide backbone ions retaining an intact or cleaved cross-linker remnant— displayed an inverse dependence on collision energy: lower energy (NCE 20) preserved the highest proportion of *b*/*y*[*lc*/*sc*] ions (e.g., 21% for BDG), whereas excessive energy (NCE 40) promoted secondary fragmentation of these modified stubs into bare *b*/*y* ions and free reporter ions (dropping to 15% for BDG; Figure 5, upper right). Conversely, both the relative intensity and occurrence frequency of the cyclized reporter ions increased sharply with collision energy (Figure 5, lower panels). At NCE 20, BDG-154(+) exhibited a mean relative intensity of only 13% and appeared in 66% of cross-linked spectra, whereas raising the NCE or applying SCE increased its relative intensity and occurrence frequency of the reporter ion.

**Figure 5.**
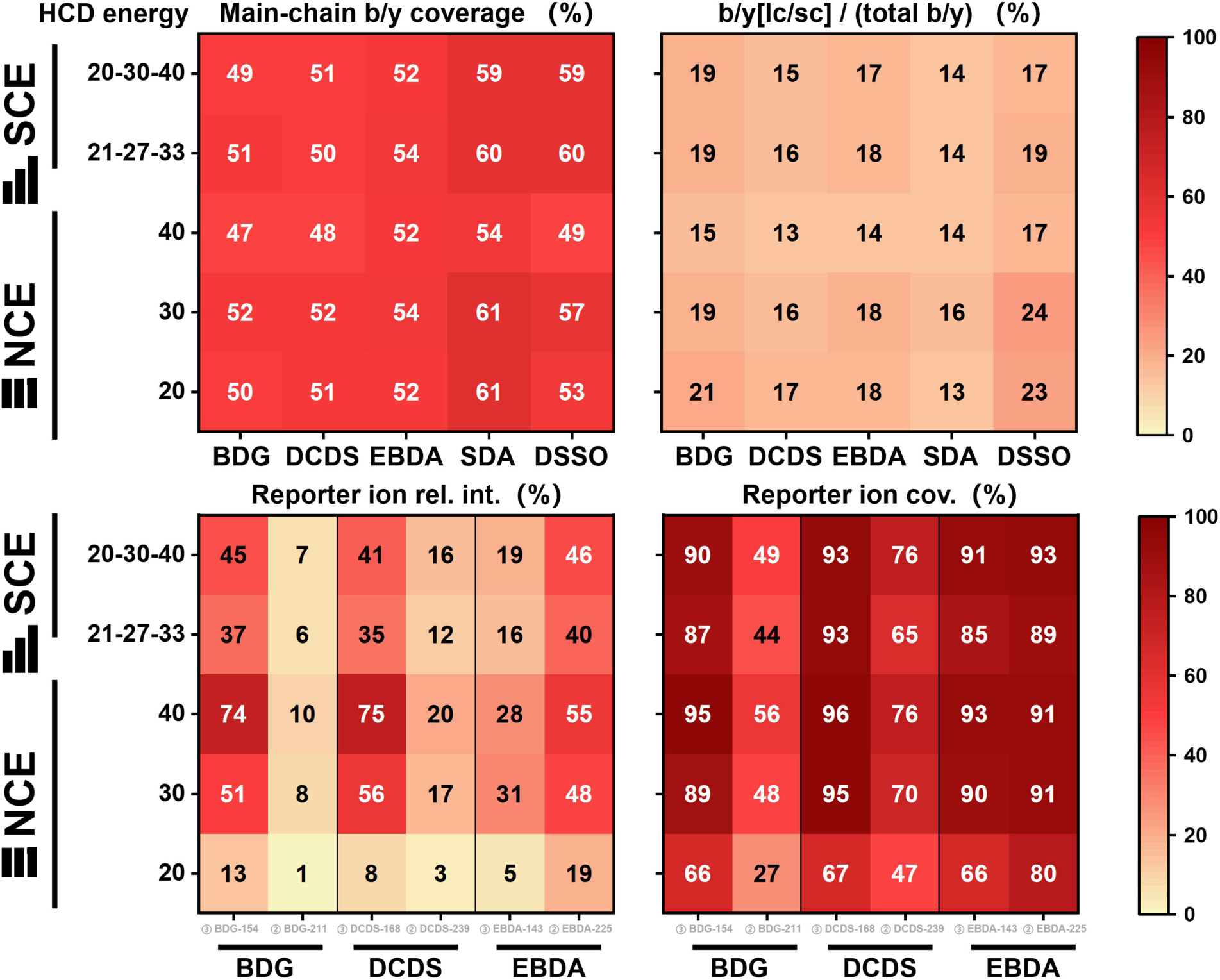
Comparison of peptide backbone fragmentation and reporter-ion formation across HCD energy regimes. Heatmaps summarizing fragmentation metrics in photo-cross-linked AdK across five HCD settings. The upper panels display overall peptide backbone *b*/*y* ion coverage (%, upper left) and the fraction of cross-linker-modified *b*/*y*[*lc*/*sc*] sites among matched backbone fragments (%, upper right) for the five cross-linkers evaluated. The lower panels show the spectrum-averaged relative intensity (%, lower left) and occurrence frequency (reporter-ion coverage, %, lower right) for pathway ③ and pathway ② reporter ions of BDG (BDG-154(+) vs. BDG-211(+)), DCDS (DCDS-168(+) vs. DCDS-239(+)), and EBDA (EBDA-143(+) vs. EBDA-225(+)), respectively. All datasets were filtered at 5% spectrum-level FDR and include mono-links, loop-links, and inter-peptide cross-links.

Because reliable cross-link assignment requires simultaneously observing sequence-informative *b*/*y* ladders, site-defining *b*/*y*[*lc*/*sc*] ions, and diagnostic reporter ions within the same MS^2^ spectrum, we further quantified the co-occurrence of *b*/*y*[*lc*/*sc*] sites and reporter ions (Figure S7). Intermediate and stepped energy regimes, specifically SCE 21–27–33 (55% co-occurrence for BDG-154(+) and 50% for DCDS-168(+)), SCE 20–30–40 (53% and 47%), and NCE 30 (53% and 51%), outperformed both NCE 20 (46% and 43%) and NCE 40 (44% and 40%). These energy-resolved trends not only corroborate the stepwise energetics of the gas-phase cascade rearrangement but also establish a practical HCD acquisition guideline for high-confidence photo-XL-MS.

## DISCUSSION

What began as an effort to exploit the gas-phase cleavage mechanism of our previously developed homo-bifunctional alkyl diazirine cross-linking reagent, BDG, led to the serendipitous discovery of a diagnostic reporter ion, BDG-154(+). Differing from the well-known MS-cleavable cross-linkers and protein interaction reporters that rely on pre-engineered, chemically labile bonds^14,15,16^, the self-reporting capability of BDG is implicitly built in an otherwise chemically stable amide–diazirine scaffold and is unlocked only upon collisional activation during MS. By combining solution-phase stability with gas-phase self-reporting, BDG overcomes the long-standing trade-off between probe robustness and spectral interpretability in photo-cross-linking mass spectrometry (PXL-MS).

Integrated computational, tandem mass spectrometry, and structure–activity analyses establish the physical organic design principles governing this gas-phase cascade rearrangement yielding this reporter ion. Following the cleavages at both diazirine reaction sites, intramolecular Coulombic repulsion within the doubly charged bis-oxazolinium intermediate (BDG-212(2+)) provides the electrostatic driving force for charge-separating fragmentation (pathway ③), while amide-bond conjugation stabilizes the ring-opened acyl-oxonium intermediate and facilitates iminium elimination. Crucially, whether a homo-bifunctional diazirine can undergo this cascade rearrangement depends on both amide connectivity and linker length.

In BDG, nucleophilic attack initiated by the amide carbonyl oxygen places the nitrogen atom endocyclic within the nascent oxazolinium ring, positioning it for subsequent transannular ring fusion. By contrast, inverting the amide orientation in PXL reagent EBDA blocks bicyclic formation and arrests fragmentation primarily at the intact-arm ion EBDA-225(+). Moreover, the three-methylene spacer of BDG enables the closure of an unstrained, resonance-stabilized [5,6]-fused bicyclic *N*-oxonium cation (BDG-154(+)), an optimal geometry not achieved by the shorter BD2 or longer BD4 homologs. The same ring-size principle explains why DCD stalls at the primary ion, whereas a shortened spacer in DCDS yields a [6,6]-fused bicyclic reporter ion (DCDS-168(+)) while improving aqueous solubility of the reagent.

From a practical analytical standpoint, realizing the full benefit of this cascade requires matching collisional activation to the competing kinetics of rearrangement pathways and peptide backbone cleavage. Because diazirine-adduct cleavage proceeds non-sequentially alongside amide backbone dissociation (unlike pre-engineered MS-cleavable cross-linkers such as DSSO^28^), stepped collision energy (SCE) regimens—most notably SCE 21–27–33—provide an energetic compromise, supplying sufficient internal vibrational energy to drive BDG-154(+) formation while preserving sequence-informative *b*/*y* ladders and site-defining *b*/*y*[*lc*/*sc*] fragments.

Spectral purity is equally important. BDG-154(+) occupies a virtually background-free mass window, whereas competing ions such as BDG-211(+) and EBDA-143(+) suffer from substantial endogenous interference from naturally occurring peptide fragment ions. Consequently, post-search spectral filtering with BDG-154(+) significantly suppresses decoy matches, blank leakage, and structural mismatches without sacrificing identification sensitivity. Looking ahead, incorporating BDG-154(+) into search-engine scoring algorithms or deploying it as a real-time MS^2^ diagnostic trigger for targeted MS^3^ acquisition will further enhance detection depth in complex samples.

In summary, by elucidating the gas-phase cascade reactions of bis-diazirines, we have established a mechanistically guided framework for designing self-reporting PXLs. Combining broad multi-residue reactivity, light-triggered on-demand temporal control, and background-free diagnostic power, BDG and its underlying design principle provide a chemical platform for capturing transient protein interactions and mapping dynamic conformational states^35^.

## METHODS

### Chemicals and proteins

The diazirine photo-cross-linkers BDG (*N*^1^,*N*^5^-bis((3-methyl-^3^*H*-diazirin-3-yl)methyl)glutaramide), BD2 (*N*^1^,*N*^4^-bis((3-methyl-^3^*H*-diazirin-3-yl)methyl)succinamide), BD4 (*N*^1^,*N*^6^-bis((3-methyl-^3^*H*-diazirin-3-yl)methyl)adipamide), EBDA (*N*,*N*′-(ethane-1,2-diyl)bis(3-(3-methyl-^3^*H*-diazirin-3-yl)propanamide)), DCD (*N*^1^,*N*^8^-bis(2-(3-methyl-^3^*H*-diazirin-3-yl)ethyl)octanediamide) and DCDS (*N*^1^,*N*^5^-bis(2-(3-methyl-^3^*H*-diazirin-3-yl)ethyl)glutaramide) were synthesized in-house as described below; SDA (succinimidyl 4,4′-azipentanoate) was purchased from Bidepharm (Shanghai, China, CAS Registry No. 1239017-80-1), and DSSO (disuccinimidyl sulfoxide) was purchased from Thermo Fisher Scientific (catalog number A33545). Adenylate kinase (AdK) was expressed and purified in-house, and *E. coli* lysate was freshly prepared for each experiment, as described below.

### Synthesis of photo-cross-linking reagents

The cross-linking reagents were synthesized from two diazirine-bearing amines, (3-methyl-^3^*H*-diazirin-3-yl)methanamine hydrochloride (aminomethyl diazirine, AMD) and 2-(3-methyl-^3^*H*-diazirin-3-yl)ethan-1-amine hydrochloride (aminoethyl diazirine, AED), as well as the corresponding disuccinimidyl esters. In a typical procedure, the ester and the amine hydrochloride were dissolved or suspended in dichloromethane (DCM); triethylamine (TEA) was added dropwise, and the mixture was stirred at rt in the dark for 16–24 h. The mixture was diluted with DCM, washed with water, and dried over anhydrous Na_2_SO_4_, which was concentrated under reduced pressure. The residue was triturated with methyl *tert*-butyl ether (MTBE) and filtered. The resulting filter cake was dissolved in acetone, filtered to remove insoluble impurities, and the filtrate was concentrated to dryness under reduced pressure. The product was obtained as white solids in 40–90% yield. Purity and identity were confirmed by ^1^H NMR (400 MHz), ^13^C NMR (125 MHz; 500 MHz spectrometer), and high-resolution ESI-MS. DCD and DCDS were prepared according to the procedure reported in patent application CN115536566B. NMR and HRMS spectra are provided in the Supporting Information (Figures S8–S25).

**BD2** disuccinimidyl succinate (375 mg, 1.2 mmol), AMD (271 mg, 2.2 mmol) and TEA (665 μL, 4.8 mmol) in DCM (15 mL), 24 h; white solid (172.7 mg). ^1^H NMR (400 MHz, CDCl_3_) *δ* 5.97 (*s*, 2H), 3.25 (*d*, *J* = 6.1 Hz, 4H), 2.50 (*s*, 4H), 1.06 (*s*, 6H). ESI-MS (*m/z*): [M+H]^+^ calcd for C_10_H_17_N_6_O_2_^+^, 253.1408; found, 253.1405.

**BDG** disuccinimidyl glutarate (393 mg, 1.2 mmol), AMD (271 mg, 2.2 mmol) and TEA (665 μL, 4.8 mmol) in DCM (10 mL), 24 h; white solid (137.7 mg). ^1^H NMR (400 MHz, CDCl_3_) *δ* 5.71 (*s*, 2H), 3.31 (*d*, *J* = 6.2 Hz, 4H), 2.22 (*t*, *J* = 6.8 Hz, 4H), 1.93 (*quint*, *J* = 6.8 Hz, 2H), 1.09 (*s*, 6H). ESI-MS (*m/z*): [M+H]^+^ calcd for C_11_H_19_N_6_O_2_^+^, 267.1564; found, 267.1563.

**BD4** disuccinimidyl adipate (816 mg, 2.4 mmol), AMD (632 mg, 5.2 mmol) and TEA (1,405 μL, 10.1 mmol) in DCM (30 mL), 24 h; white solid (495 mg). ^1^H NMR (400 MHz, CDCl_3_) *δ* 5.65 (*s*, 2H), 3.28 (*d*, *J* = 6.2 Hz, 4H), 2.20 (*t*, *J* = 6.2 Hz, 4H), 1.64 (m, 4H), 1.08 (*s*, 6H). ESI-MS (*m/z*): [M+K]^+^ calcd for C_12_H_20_N_6_O_2_K^+^, 319.1279; found, 319.1280.

**DCD** DSS (368 mg, 1.0 mmol), AED (285 mg, 2.1 mmol) and TEA (990 μL, 7.1 mmol) in DCM (12 mL), 16 h; white solid (237 mg). ^1^H NMR (400 MHz, CDCl_3_) *δ* 5.65 (*s*, 2H), 3.17 (*q*, *J* = 6.4 Hz, 4H), 2.18 (*t*, *J* = 7.5 Hz, 4H), 1.64 (*quint*, *J* = 7.2 Hz, 4H), 1.60 (*t*, *J* = 6.8 Hz, 4H), 1.35 (*m*, 4H), 1.05 (*s*, 6H). ESI-MS (*m/z*): [M+K]^+^ calcd for C_16_H_28_N_6_O_2_K^+^, 375.1905; found, 375.1919.

**DCDS** disuccinimidyl glutarate (326 mg, 1.0 mmol), AED (285 mg, 2.1 mmol) and TEA (990 μL, 7.1 mmol) in DCM (15 mL), 16 h; white solid (174 mg). ^1^H NMR (400 MHz, CDCl_3_) *δ* 5.99 (*s*, 2H), 3.19 (*q*, *J* = 6.4 Hz, 4H), 2.27 (*t*, *J* = 6.9 Hz, 4H), 1.99 (*quint*, *J* = 6.9 Hz, 2H), 1.61 (*t*, *J* = 6.7 Hz, 4H), 1.05 (*s*, 6H). ESI-MS (*m/z*): [M+Na]^+^ calcd for C_13_H_22_N_6_O_2_Na^+^, 317.1696; found, 317.1685.

**EBDA** SDA (494 mg, 2.19 mmol) in DCM (10 mL) was added dropwise to ethylenediamine (69 μL, 1.03 mmol) and TEA (334 μL, 2.4 mmol) in DCM (5 mL), and the mixture was stirred at rt for 24 h; white solid (255 mg). ^1^H NMR (400 MHz, DMSO-*d*_6_) *δ* 7.86 (*s*, 2H), 3.06 (*t*, *J* = 2.6 Hz, 4H), 1.94 (*t*, *J* = 7.8 Hz, 4H), 1.56 (*t*, *J* = 7.8 Hz, 4H), 0.98 (*s*, 6H). ESI-MS (*m/z*): [M+K]^+^ calcd for C_12_H_20_N_6_O_2_K^+^, 319.1279; found, 319.1270.

### Protein expression, purification and lysate preparation

Recombinant *E. coli* adenylate kinase (AdK; UniProt P69441) was expressed and purified as previously described^36^. Purified AdK was concentrated to 1 mM in MS buffer (20 mM HEPES, 150 mM NaCl, pH 7.4), flash-frozen in liquid nitrogen, and stored at −80 °C.

*E. coli* lysate was prepared from Lemo21(DE3) cells grown in LB medium at 37 °C to OD_600_ ≈ 1.1. Cells were harvested (5,000 rpm, 20 min), resuspended in 70 mL of MS buffer (20 mM HEPES, 150 mM NaCl, pH 7.4) and lysed with a high-pressure homogenizer (80 MPa, 5 min). Nucleic acids were precipitated with 0.14 g of polyethylenimine (average *M_w_* 25,000) and removed by centrifugation; proteins in the supernatant were then precipitated with 33 g of ammonium sulfate. The protein pellet was dissolved in 20 mL of MS buffer and filtered through a 0.45 μm membrane. The final protein concentration was estimated with the BCA kit (Thermo Scientific Pierce, 0.9 mg/mL), and aliquots of 0.5 mL were flash-frozen and stored at −80 °C.

### In vitro photo-cross-linking reaction and trypsin digestion

AdK (1 mg/mL) was incubated with 10 mM cross-linking reagent in SEC buffer (20 mM HEPES, 20 mM NaCl, 5 mM MgCl_2_, pH 7.8) at rt for 30 min. DCD was first dissolved in DMSO as a 100 mM stock solution, owing to its limited solubility. The protein was irradiated at 365 nm (100 mW cm^-2^) for 2 min. For the proteome sample, *E. coli* lysate (approx. 1 mg/mL total protein) was cross-linked under otherwise identical conditions, and a blank sample without cross-linker was processed in parallel. Cross-linked samples were loaded onto 10 kDa MWCO ultrafiltration filters, washed twice with 200 μL of 50 mM ammonium bicarbonate, and centrifuged at 12,000 × *g* for 20 min. Proteins were then reduced with 5 mM DTT at 56 °C for 30 min and alkylated with 11 mM iodoacetamide in the dark for 20 min, with centrifugation at 12,000 × *g* after each step. After digestion with 0.25 μg of trypsin in 50 mM ammonium bicarbonate at 37 °C overnight, the digest was quenched with 10% formic acid, and the peptides were recovered by centrifugation, dried under vacuum, and reconstituted in 20 μL of 0.1% formic acid.

### LC–MS^n^ analysis

Peptides were separated on a Thermo Vanquish Neo nano-UPLC system coupled to an Orbitrap Fusion Lumos mass spectrometer (Thermo Fisher Scientific) through an Acclaim PepMap RSLC column (75 μm i.d., 250 mm, C18) with a 120 min gradient at 0.300 μL/min. Mobile phases were 0.1% formic acid (A) and 80% acetonitrile with 0.1% formic acid (B). Data were acquired in data-dependent mode with Xcalibur (v4.7.69.37), using full scans in the Orbitrap (375–1500 *m/z*, 60,000 resolution) followed by data-dependent MS/MS scans, FAIMS^37^ (high-field asymmetric waveform ion mobility spectrometry) compensation voltages of −43 and −63 V, and a cycle time of 2 s. Normalized collision energies were varied, either fixed (NCE 20, 30 and 40) or stepped (SCE 20–30–40 and SCE 21–27–33). For MS^3^, precursor ions were selected on the characteristic reporter ions of BDG-211(+) (*m/z* 211.144), BDG-154(+) (*m/z* 154.086), DCDS-168(+) (*m/z* 168.102) and DCDS-239(+) (*m/z* 239.175), and four MS^3^ scans were acquired at NCE 40 within a 2 s cycle.

### Database search and cross-link identification

Raw data were processed with pParse^38^ and searched with pLink3 (v3.0.17)^19^. AdK data were searched against the *E. coli* adenylate kinase sequence (UniProt P69441). The proteomics data were searched in two steps: first against the complete *E. coli* proteome (UniProt UP000000625), and then against the top 500 proteins ranked by the number of regular (type 0) target PSMs in the initial search. Trypsin was specified with up to three missed cleavages, and precursor and fragment tolerances were set to 20 ppm, with carbamidomethylation of cysteine as a fixed modification and oxidation of methionine as a variable modification. Peptide masses were restricted to 600–6000 Da and peptide lengths to 6–60 residues, and the minimum charge state of cross-linked precursors was set to 3. Linker masses were defined as follows: BDG 210.137 Da, BD2 196.121 Da, BD4 224.152 Da, DCDS 238.168 Da, DCD 280.215 Da, EBDA 224.152 Da, SDA 82.042 Da and DSSO 158.004 Da. For BDG, photo-site cleavage (lc/sc = 210.137/0.000 Da) and amide-bond cleavage (lc/sc = 170.106/40.031 Da) were defined separately. Cross-linked peptides were classified as regular (type 0), mono-link (type 1), loop-link (type 2) and cross-link (type 3); results were filtered at the spectrum level at 1% and 5% FDR, estimated as decoy/target.

### Reporter-ion and b/y[lc/sc] analysis

Reporter ions were defined as the protonated residual arms generated upon double cleavage of the cross-linker backbone and were matched against all MS^2^ spectra within 20 ppm. For each reporter ion, the relative intensity (reporter-ion intensity divided by the base-peak intensity) was computed. In parallel, *b*/*y*[*lc*/*sc*] ions and the *b*/*y* variants retaining the long or short arm after a single cleavage were annotated to infer cleavage sites. Spectra were grouped as regular peptides and linked peptides (mono-link, loop-link and cross-link). Two associated diagnostic ions were evaluated independently for each diazirine cross-linker, namely BDG-211 and BDG-154, DCDS-239 and DCDS-168, and EBDA-225 and EBDA-143. A spectrum was retained when the selected reporter ion was present in its MS^2^ spectrum. For SDA, the side-chain fragmentation fingerprint (sFFP) rule was applied^10^. For DSSO, the canonical pair of fragment ions separated by Δ*m* = 31.97 Da^28^, which corresponds to the short- and long-arm products of the same backbone cleavage, was used as the filter. Theoretical ions were matched within 20 ppm.

### Error-rate assessment and cross-link distance computation

Identification quality was assessed with three error-rate metrics computed at the spectrum level upon MS^2^ filtering by the corresponding characteristic reporter ion. The decoy rate was calculated across all peptide types as the number of non-target (decoy) identifications divided by the number of target identifications. Blank leakage was defined as the combined number of mono-, loop-, and cross-link identifications detected in the blank control divided by the corresponding count in the respective cross-linker-treated sample. Structure mismatch was defined as the fraction of cross-links whose back-calculated Cα–Cα distance exceeds 25 Å based on the crystal structure (PDB: 1AKE). AdK comprises the CORE domain (residues 1–29, 60–121 and 160–214), the AMP-binding domain (residues 30–59) and the ATP-binding domain (residues 122–159); cross-links filtered at 5% spectrum-level FDR were mapped onto the structure and visualized in PyMOL (v3.1.0).

### Quantum chemistry DFT calculation

All calculations were performed in the gas phase using ORCA (v6.1.1)^39^ with the *r*^2^SCAN-3c composite method^40^, which combines the *r*^2^SCAN functional with the def2-mTZVPP basis set, the D4 dispersion correction, and the geometrical counterpoise (gCP) correction for basis-set superposition error. Geometries were optimized using the TightOpt and TightSCF convergence criteria, with all species treated as closed-shell singlets. Reactants, NMA, NMAH^+^, and separated products were optimized independently. Fragmentation and proton-transfer reaction energies were evaluated from electronic energies as Δ*E*_frag_ = Σ*_i_ E*(*P_i_*) − *E*(*R*) and Δ*E*_PT_ = *E*(*M*^+^) + *E*(*BH*^+^) − *E*(*D*^2+^) − *E*(*B*), respectively. Numerical harmonic frequency calculations (central differences, 0.005 bohr displacement) confirmed that all optimized geometries correspond to true local minima.

### Statistics

The relative intensities of the reporter ions were compared using Welch’s two-sample *t*-test. Enrichment of reporter ions in target versus decoy spectra was assessed using Fisher’s exact test followed by Benjamini–Hochberg correction, with adjusted *p* values reported as *q*. The number of *b*/*y*[*lc*/*sc*] sites per PSM between the two cleavage-site definitions was compared using the Mann–Whitney *U* test. All tests were two-sided, with \*\*\**p* < 0.001 for Welch’s *t*-test and the Mann–Whitney *U* test.

## DATA AVAILABILITY

All raw mass spectrometry data have been deposited in the ProteomeXchange Consortium (https://proteomecentral.proteomexchange.org) via the iProX partner repository with the dataset identifier PXD086864 and the iProX accession IPX0020934000.^41,42^

## ASSOCIATED CONTENT

### Supporting Information

Compound characterization by NMR and HRMS (Figures S8–S25); additional cross-linking and MS/MS data (Figures S1–S3, S5, and S6); the co-occurrence analysis across collision-energy regimes (Figure S7); DFT calculation details and reaction energies (Figure S4 and Table S1); and the tabulated identification statistics underlying Figure 4 (Table S2, provided as a separate Excel file).

## Author Contributions

‡Y.J. and X.L. contributed equally to this work. Y.J. and X.L. performed the experiments and analyzed the data. X.L. synthesized the probes. H.L. performed all theoretical calculations. X.Z. tuned the mass spectrometer system to meet customized acquisition requirements. R.Z. participated in data interpretation. Y.J., X.L. and C.T. wrote the manuscript with comments from all authors. All authors reviewed the final manuscript.

## Notes

The authors declare no competing financial interest.

## ACKNOWLEDGMENTS

This work was supported by the National Natural Science Foundation of China (Grant No. 224B2401), National Key R&D Program of China (Grant No. 2023YFF1205600) and Interdisciplinary Disciplines Break-through Plan of the Ministry of Education of China (Grant No. JYB2025XDXM502). We are grateful to Prof. Si-min He and the pFind team for their technical guidance. We thank Prof. Jian Liu (College of Chemistry and Molecular Engineering, Peking University) for his advice. We also thank the State Key Laboratory of Natural and Biomimetic Drugs at Peking University for providing mass spectrometry services. This work used the computational resources in the IKKEM intelligent computing center.

## ABBREVIATIONS

AdK: adenylate kinase;
AED: 2-(3-methyl-^3^*H*-diazirin-3-yl)ethan-1-amine;
AMD: (3-methyl-^3^*H*-diazirin-3-yl)methanamine;
BD2: *N*^1^,*N*^4^-bis((3-methyl-^3^*H*-diazirin-3-yl)methyl)succinamide;
BD4: *N*^1^,*N*^6^-bis((3-methyl-^3^*H*-diazirin-3-yl)methyl)adipamide;
BDG: *N*^1^,*N*^5^-bis((3-methyl-^3^*H*-diazirin-3-yl)methyl)glutaramide;
CORE: core domain of AdK; DCD, *N*^1^,*N*^8^-bis(2-(3-methyl-^3^*H*-diazirin-3-yl)ethyl)octanediamide;
DCDS: *N*^1^,*N*^5^-bis(2-(3-methyl-^3^*H*-diazirin-3-yl)ethyl)glutaramide;
DSS: disuccinimidyl suberate; DSSO, disuccinimidyl sulfoxide;
EBDA: *N*,*N*′-(ethane-1,2-diyl)bis(3-(3-methyl-^3^*H*-diazirin-3-yl)propanamide);
FDR: false discovery rate;
HCD: higher-energy collisional dissociation;
NCE: normalized collision energy;
NHS: *N*-hydroxysuccinimide; PSM, peptide–spectrum match;
PXL: photo-cross-link;
PXL-MS: photo-cross-linking mass spectrometry;
SCE: stepped collision energy;
SDA: succinimidyl 4,4′-azipentanoate
XL-MS: cross-linking mass spectrometry.

## For Table of Contents Only

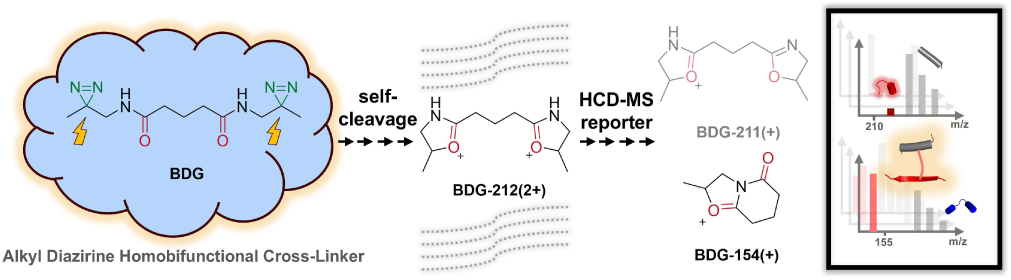

## REFERENCES

(1) Rappsilber, J.; Siniossoglou, S.; Hurt, E. C.; Mann, M. A Generic Strategy To Analyze the Spatial Organization of Multi-Protein Complexes by Cross-Linking and Mass Spectrometry. Anal. Chem. 2000, 72 (2), 267–275. DOI: 10.1021/ac991081o.

(2) Wang, J.-H.; Gong, Z.; Dong, X.; Liu, S.-Q.; Tang, Y.-L.; Lei, X.; Tang, C.; Dong, M.-Q. Fast cross-linking by DOPA2 promotes the capturing of a stereospecific protein complex over nonspecific encounter complexes. Biophys. Rep. 2022, 8 (5–6), 239–252. DOI: 10.52601/bpr.2022.220014.

(3) Li, K.; Xie, X.; Gao, R.; Chen, Z.; Yang, M.; Wen, Z.; Weng, Y.; Fan, X.; Zhang, G.; Liu, L.;, et al. Spatiotemporal protein interactome profiling through condensation-enhanced photocrosslinking. Nat. Chem. 2025, 17 (1), 111–123. DOI: 10.1038/s41557-024-01663-1.

(4) Piersimoni, L.; Kastritis, P. L.; Arlt, C.; Sinz, A. Cross-Linking Mass Spectrometry for Investigating Protein Conformations and Protein–Protein Interactions—A Method for All Seasons. Chem. Rev. 2022, 122 (8), 7500–7531. DOI: 10.1021/acs.chemrev.1c00786.

(5) Belsom, A.; Rappsilber, J. Anatomy of a crosslinker. Curr. Opin. Chem. Biol. 2021, 60, 39–46. DOI: 10.1016/j.cbpa.2020.07.008.

(6) Mishra, P. K.; Yoo, C. M.; Hong, E.; Rhee, H. W. Photo-crosslinking: An Emerging Chemical Tool for Investigating Molecular Networks in Live Cells. ChemBioChem 2020, 21 (7), 924–932. DOI: 10.1002/cbic.201900600.

(7) Brunner, J.; Senn, H.; Richards, F. M. 3-Trifluoromethyl-3-phenyldiazirine. A new carbene generating group for photolabeling reagents. J. Biol. Chem. 1980, 255 (8), 3313–3318. DOI: 10.1016/S0021-9258(19)85701-0.

(8) West, A. V.; Muncipinto, G.; Wu, H.-Y.; Huang, A. C.; Labenski, M. T.; Jones, L. H.; Woo, C. M. Labeling Preferences of Diazirines with Protein Biomolecules. J. Am. Chem. Soc. 2021, 143 (17), 6691–6700. DOI: 10.1021/jacs.1c02509.

(9) Jiang, Y.; Zhang, X.; Nie, H.; Fan, J.; Di, S.; Fu, H.; Zhang, X.; Wang, L.; Tang, C. Dissecting diazirine photo-reaction mechanism for protein residue-specific cross-linking and distance mapping. Nat. Commun. 2024, 15 (1), 6060. DOI: 10.1038/s41467-024-50315-y.

(10) Jiang, Y.; Zhao, R.; Mao, P.; Liang, F.; Lu, X.; Fan, J.; Zhang, X.; Tang, C. Inherent MS-cleavability of diazirine photo-cross-links enables residue-level structural analysis. Nat. Commun. 2026, 17 (1), 6558. DOI: 10.1038/s41467-026-73272-0.

(11) Thompson, A.; Schäfer, J.; Kuhn, K.; Kienle, S.; Schwarz, J.; Schmidt, G.; Neumann, T.; Hamon, C. Tandem Mass Tags: A Novel Quantification Strategy for Comparative Analysis of Complex Protein Mixtures by MS/MS. Anal. Chem. 2003, 75 (8), 1895–1904. DOI: 10.1021/ac0262560.

(12) Potel, C. M.; Lemeer, S.; Heck, A. J. R. Phosphopeptide Fragmentation and Site Localization by Mass Spectrometry: An Update. Anal. Chem. 2019, 91 (1), 126–141. DOI: 10.1021/acs.analchem.8b04746.

(13) Speers, A. E.; Cravatt, B. F. A Tandem Orthogonal Proteolysis Strategy for High-Content Chemical Proteomics. J. Am. Chem. Soc. 2005, 127 (28), 10018–10019. DOI: 10.1021/ja0532842.

(14) Tang, X.; Munske, G. R.; Siems, W. F.; Bruce, J. E. Mass Spectrometry Identifiable Cross-Linking Strategy for Studying Protein–Protein Interactions. Anal. Chem. 2005, 77 (1), 311–318. DOI: 10.1021/ac0488762.

(15) Steigenberger, B.; Albanese, P.; Heck, A. J. R.; Scheltema, R. A. To Cleave or Not To Cleave in XL-MS? J. Am. Soc. Mass Spectrom. 2020, 31 (2), 196–206. DOI: 10.1021/jasms.9b00085.

(16) Müller, M. Q.; Dreiocker, F.; Ihling, C. H.; Schäfer, M.; Sinz, A. Cleavable cross-linker for protein structure analysis: reliable identification of cross-linking products by tandem MS. Anal. Chem. 2010, 82 (16), 6958–6968. DOI: 10.1021/ac101241t.

(17) Weisbrod, C. R.; Chavez, J. D.; Eng, J. K.; Yang, L.; Zheng, C.; Bruce, J. E. In Vivo Protein Interaction Network Identified with a Novel Real-Time Cross-Linked Peptide Identification Strategy. J. Proteome Res. 2013, 12 (4), 1569–1579. DOI: 10.1021/pr3011638.

(18) Olsen, J. V.; Macek, B.; Lange, O.; Makarov, A.; Horning, S.; Mann, M. Higher-energy C-trap dissociation for peptide modification analysis. Nat. Methods 2007, 4 (9), 709–712. DOI: 10.1038/nmeth1060.

(19) Chen, Z.-L.; Meng, J.-M.; Cao, Y.; Yin, J.-L.; Fang, R.-Q.; Fan, S.-B.; Liu, C.; Zeng, W.-F.; Ding, Y.-H.; Tan, D.;, et al. A high-speed search engine pLink 2 with systematic evaluation for proteome-scale identification of cross-linked peptides. Nat. Commun. 2019, 10 (1), 3404. DOI: 10.1038/s41467-019-11337-z.

(20) Xie, Y.; Wang, J.; Yang, L.; Tao, J.; Xu, Y.; Hu, Y.; Zou, G.; Su, Y.; Liu, M.; Sun, H.;, et al. Transient Cross-linking Mass Spectrometry: Taking Conformational Snapshots of Proteins. Anal. Chem. 2025, 97 (10), 5488–5497. DOI: 10.1021/acs.analchem.4c04939.

(21) Ser, Z.; Ong, A. G. M.; Wang, S. M.; Sobota, R. M. Towards a universal cross-linking mass spectrometry approach for protein structure analysis with homo-bi-functional photo-activatable cross-linkers. *Commun*. Biol. 2025, 9 (1), 128. DOI: 10.1038/s42003-025-09407-8.

(22) Atik, A. E.; Hernandez, O.; Maître, P.; Yalcin, T. Specific rearrangement reactions of acetylated lysine containing peptide bn (n = 4–7) ion series. J. Mass Spectrom. 2014, 49 (12), 1290–1297. DOI: 10.1002/jms.3462.

(23) Dudev, T.; Lim, C. Ring Strain Energies from ab Initio Calculations. J. Am. Chem. Soc. 1998, 120 (18), 4450–4458. DOI: 10.1021/ja973895x.

(24) Page, M. I.; Jencks, W. P. Entropic Contributions to Rate Accelerations in Enzymic and Intramolecular Reactions and the Chelate Effect. Proc. Natl. Acad. Sci. U.S.A. 1971, 68 (8), 1678–1683. DOI: 10.1073/pnas.68.8.1678.

(25) Mammen, M.; Shakhnovich, E. I.; Whitesides, G. M. Using a Convenient, Quantitative Model for Torsional Entropy To Establish Qualitative Trends for Molecular Processes That Restrict Conformational Freedom. J. Org. Chem. 1998, 63 (10), 3168–3175. DOI: 10.1021/jo970943n.

(26) Walzthoeni, T.; Claassen, M.; Leitner, A.; Herzog, F.; Bohn, S.; Förster, F.; Beck, M.; Aebersold, R. False discovery rate estimation for cross-linked peptides identified by mass spectrometry. Nat. Methods 2012, 9 (9), 901–903. DOI: 10.1038/nmeth.2103.

(27) Lenz, S.; Sinn, L. R.; O’Reilly, F. J.; Fischer, L.; Wegner, F.; Rappsilber, J. Reliable identification of protein-protein interactions by crosslinking mass spectrometry. Nat. Commun. 2021, 12 (1), 3564. DOI: 10.1038/s41467-021-23666-z.

(28) Kao, A.; Chiu, C. L.; Vellucci, D.; Yang, Y.; Patel, V. R.; Guan, S.; Randall, A.; Baldi, P.; Rychnovsky, S. D.; Huang, L. Development of a novel cross-linking strategy for fast and accurate identification of cross-linked peptides of protein complexes. Mol. Cell. Proteomics 2011, 10 (1), M110.002212. DOI: 10.1074/mcp.M110.002212.

(29) Cao, Y.; Mao, P.-Z.; Wu, Q.-C.; Chen, Z.-L.; Yang, J.-C.; Zhao, Y.; Memetimin, A.; Chi, H.; Qi, X.-B.; He, S.-M.;, et al. To cleave or not to cleave: a systemic evaluation of DSS versus DSSO for cross-linking mass spectrometry analysis. Mol. Syst. Biol. 2026, 22 (9), 1401–1414. DOI: 10.1038/s44320-026-00222-9.

(30) Ferber, M.; Kosinski, J.; Ori, A.; Rashid, U. J.; Moreno-Morcillo, M.; Simon, B.; Bouvier, G.; Batista, P. R.; Müller, C. W.; Beck, M.;, et al. Automated structure modeling of large protein assemblies using crosslinks as distance restraints. Nat. Methods 2016, 13 (6), 515–520. DOI: 10.1038/nmeth.3838.

(31) Müller, C. W.; Schulz, G. E. Structure of the complex between adenylate kinase from Escherichia coli and the inhibitor Ap5A refined at 1.9 Å resolution: A model for a catalytic transition state. J. Mol. Biol. 1992, 224 (1), 159–177. DOI: 10.1016/0022-2836(92)90582-5.

(32) Diedrich, J. K.; Pinto, A. F. M.; Yates, J. R., III. Energy Dependence of HCD on Peptide Fragmentation: Stepped Collisional Energy Finds the Sweet Spot. J. Am. Soc. Mass Spectrom. 2013, 24 (11), 1690–1699. DOI: 10.1007/s13361-013-0709-7.

(33) Giese, S. H.; Belsom, A.; Rappsilber, J. Optimized Fragmentation Regime for Diazirine Photo-Cross-Linked Peptides. Anal. Chem. 2016, 88 (16), 8239–8247. DOI: 10.1021/acs.analchem.6b02082.

(34) Kolbowski, L.; Lenz, S.; Fischer, L.; Sinn, L. R.; O’Reilly, F. J.; Rappsilber, J. Improved Peptide Backbone Fragmentation Is the Primary Advantage of MS-Cleavable Crosslinkers. Anal. Chem. 2022, 94 (22), 7779–7786. DOI: 10.1021/acs.analchem.1c05266.

(35) Wang, J.-H.; Tang, Y.-L.; Gong, Z.; Jain, R.; Xiao, F.; Zhou, Y.; Tan, D.; Li, Q.; Huang, N.; Liu, S.-Q.;, et al. Characterization of protein unfolding by fast cross-linking mass spectrometry using di-ortho-phthalaldehyde cross-linkers. Nat. Commun. 2022, 13 (1), 1468. DOI: 10.1038/s41467-022-28879-4.

(36) Gong, Z.; Gu, X. H.; Guo, D. C.; Wang, J.; Tang, C. Protein Structural Ensembles Visualized by Solvent Paramagnetic Relaxation Enhancement. *Angew. Chem.*, Int. Ed. 2017, 56 (4), 1002–1006. DOI: 10.1002/anie.201609830.

(37) Hebert, A. S.; Prasad, S.; Belford, M. W.; Bailey, D. J.; McAlister, G. C.; Abbatiello, S. E.; Huguet, R.; Wouters, E. R.; Dunyach, J.-J.; Brademan, D. R.;, et al. Comprehensive Single-Shot Proteomics with FAIMS on a Hybrid Orbitrap Mass Spectrometer. Anal. Chem. 2018, 90 (15), 9529–9537. DOI: 10.1021/acs.analchem.8b02233.

(38) Yuan, Z.-F.; Liu, C.; Wang, H.-P.; Sun, R.-X.; Fu, Y.; Zhang, J.-F.; Wang, L.-H.; Chi, H.; Li, Y.; Xiu, L.-Y.;, et al. pParse: A method for accurate determination of monoisotopic peaks in high-resolution mass spectra. Proteomics 2012, 12 (2), 226–235. DOI: 10.1002/pmic.201100081.

(39) Neese, F. Software Update: The ORCA Program System—Version 6.0. WIREs Comput. Mol. Sci. 2025, 15 (2), e70019. DOI: 10.1002/wcms.70019.

(40) Grimme, S.; Hansen, A.; Ehlert, S.; Mewes, J.-M. r2SCAN-3c: A “Swiss army knife” composite electronic-structure method. J. Chem. Phys. 2021, 154 (6), 064103. DOI: 10.1063/5.0040021.

(41) Deutsch, E. W.; Bandeira, N.; Perez-Riverol, Y.; Sharma, V.; Carver, J. J.; Mendoza, L.; Kundu, D. J.; Bandla, C.; Kamatchinathan, S.; Hewapathirana, S.;, et al. The ProteomeXchange consortium in 2026: making proteomics data FAIR. Nucleic Acids Res. 2026, 54 (D1), D459– D469. DOI: 10.1093/nar/gkaf1146.

(42) Ma, J.; Chen, T.; Wu, S.; Yang, C.; Bai, M.; Shu, K.; Li, K.; Zhang, G.; Jin, Z.; He, F.;, et al. iProX: an integrated proteome resource. Nucleic Acids Res. 2019, 47 (D1), D1211–D1217. DOI: 10.1093/nar/gky869.

