## Supplementary material for "Gas-Phase Cascade Rearrangement Enables Self-Reporting Photo-Cross-Linking with Alkyl Diazirines": SI

*Corresponding authors: Yida Jiang (jiangyida@pku.edu.cn); Chun Tang (tang_chun@pku.edu.cn).


### Contents


Table S1. Gas-phase electronic reaction energies (pathways ② and ③) ... 6
Figure S1. Internal amide-bond cleavage versus photo-site cleavage ... 2
Figure S2. Representative spectra of DCD, DCDS and EBDA ... 4
Figure S3. Reporter-ion intensities across diazirine cross-linkers ... 5
Figure S4. DFT calculations of gas-phase rearrangement pathways ... 7
Figure S5. Targeted $MS^3$ validation of sequential fragmentation ... 9
Figure S6. Reporter-ion intensities across BDG homologs ... 10
Figure S7. b/y[lc/sc] and reporter-ion co-occurrence ... 11
Figure S8. $^1H$ NMR spectrum of BD2 ... 12
Figure S9. $^{13}C$ NMR spectrum of BD2 ... 13
Figure S10. HRMS (ESI-FTMS) of BD2 ... 14
Figure S11. $^1H$ NMR spectrum of BDG ... 15
Figure S12. $^{13}C$ NMR spectrum of BDG ... 16
Figure S13. HRMS (ESI-FTMS) of BDG ... 17
Figure S14. $^1H$ NMR spectrum of BD4 ... 18
Figure S15. $^{13}C$ NMR spectrum of BD4 ... 19
Figure S16. HRMS (ESI-FTMS) of BD4 ... 20
Figure S17. $^1H$ NMR spectrum of EBDA ... 21
Figure S18. $^{13}C$ NMR spectrum of EBDA ... 22
Figure S19. HRMS (ESI-FTMS) of EBDA ... 23
Figure S20. $^1H$ NMR spectrum of DCD ... 24
Figure S21. $^{13}C$ NMR spectrum of DCD ... 25
Figure S22. HRMS (ESI-FTMS) of DCD ... 26
Figure S23. $^1H$ NMR spectrum of DCDS ... 27
Figure S24. $^{13}C$ NMR spectrum of DCDS ... 28
Figure S25. HRMS (ESI-FTMS) of DCDS ... 29

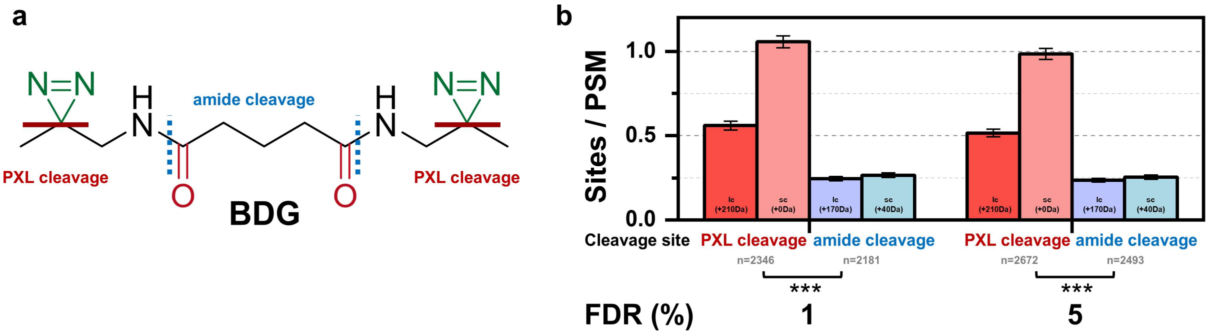


**Figure S1.** Internal amide-bond cleavage may only constitute secondary events of BDG-cross-linked peptides. (a) BDG cross-linked *E. coli* lysate was searched with pLink3 using two cleavage-site definitions: PXL cleavage (lc/sc = 210.137/0.000 Da, red lines) and amide cleavage (lc/sc = 170.106/40.031 Da, summing to 210.137 Da, blue dashed lines), in which *lc* and *sc* denote backbone fragment ions retaining the longer or shorter cross-linker stubs, respectively. Note that PXL cleavage is equivalent to the mechanism depicted in the inset of Figure 1c. (b) Number of *b/y* [lc/sc] sites per peptide spectral match (PSM) at 1% or 5% FDR. Amide-bond cleavage sites were less frequent than photo-reactive-site cleavage sites (error bars, SEM; Mann–Whitney *U* test, $p < 0.001$).

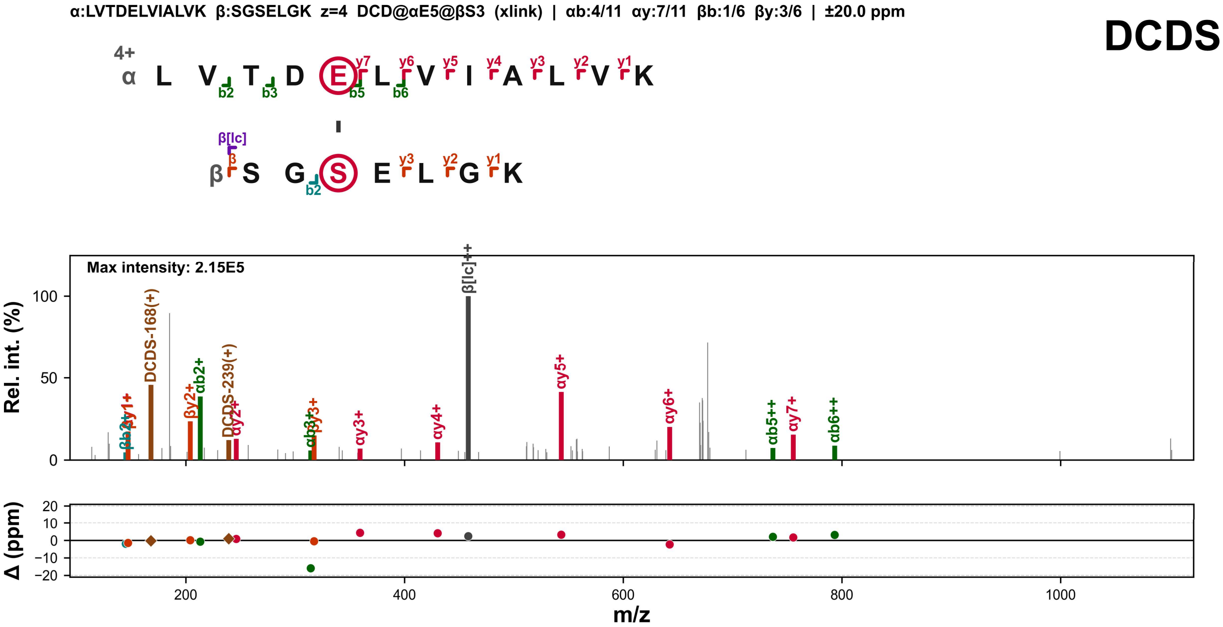

DCDS
α:LVTDELVIALVK β:SGSELGK z=4 DCD@αE5@βS3 (xlink) | αb:4/11 αy:7/11 βb:1/6 βy:3/6 | ±20.0 ppm
4+
α L V T D E L V I A L V K
y7 y6 y5 y4 y3 y2 y1
b2 b3 b5 b6
β[lc]
β
β S G S E L G K
y3 y2 y1
b2
Max intensity: 2.15E5
Rel. int. (%)
0 50 100
βb2+
αy1+
βy1+
DCDS-168(+)
βy2+
αb2+
DCDS-239(+)
αy2+
αb3+
βy3+
αy3+
αy4+
β[lc]++
αy5+
αy6+
αb5++
αy7+
αb6++
Δ (ppm)
20 10 0 −10 −20
200 400 600 800 1000
m/z


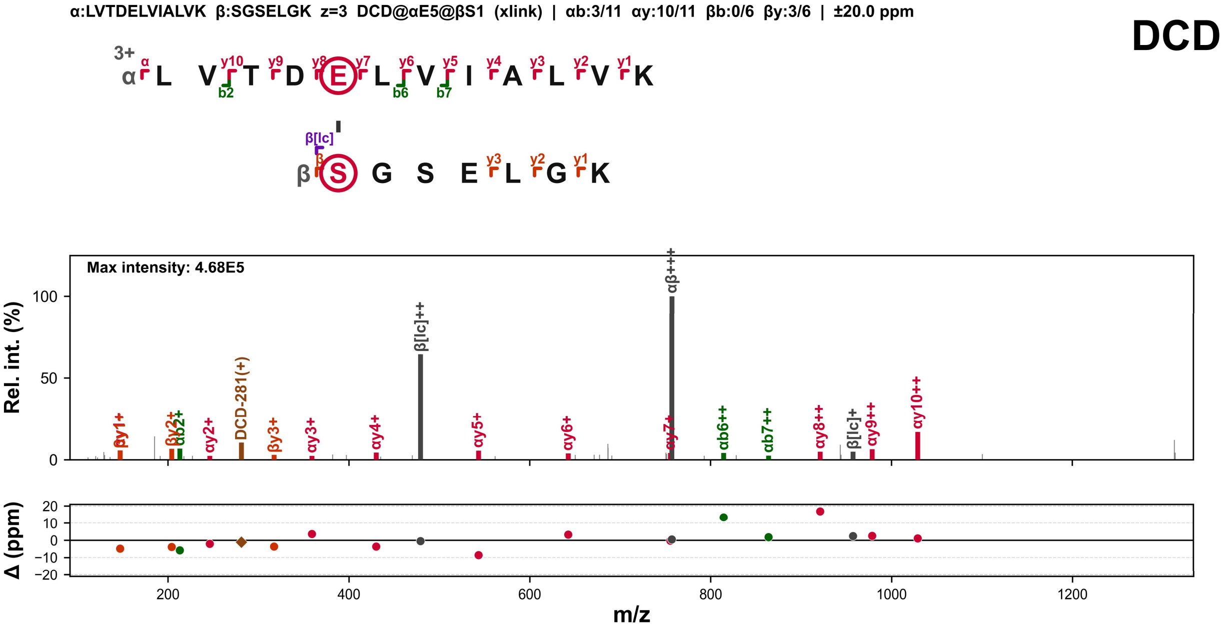

DCD
α:LVTDELVIALVK β:SGSELGK z=3 DCD@αE5@βS1 (xlink) | αb:3/11 αy:10/11 βb:0/6 βy:3/6 | ±20.0 ppm
3+
α
α L V T D E L V I A L V K
y10 y9 y8 y7 y6 y5 y4 y3 y2 y1
b2 b6 b7
β[lc]
β
β S G S E L G K
y3 y2 y1
Max intensity: 4.68E5
Rel. int. (%)
0 50 100
αy1+
βy1+
βy2+
αb2+
αy2+
DCD-281(+)
βy3+
αy3+
αy4+
β[lc]++
αy5+
αy6+
αy7+
αβ+++
αb6++
αb7++
αy8++
β[lc]+
αy9++
αy10++
Δ (ppm)
20 10 0 −10 −20
200 400 600 800 1000 1200
m/z

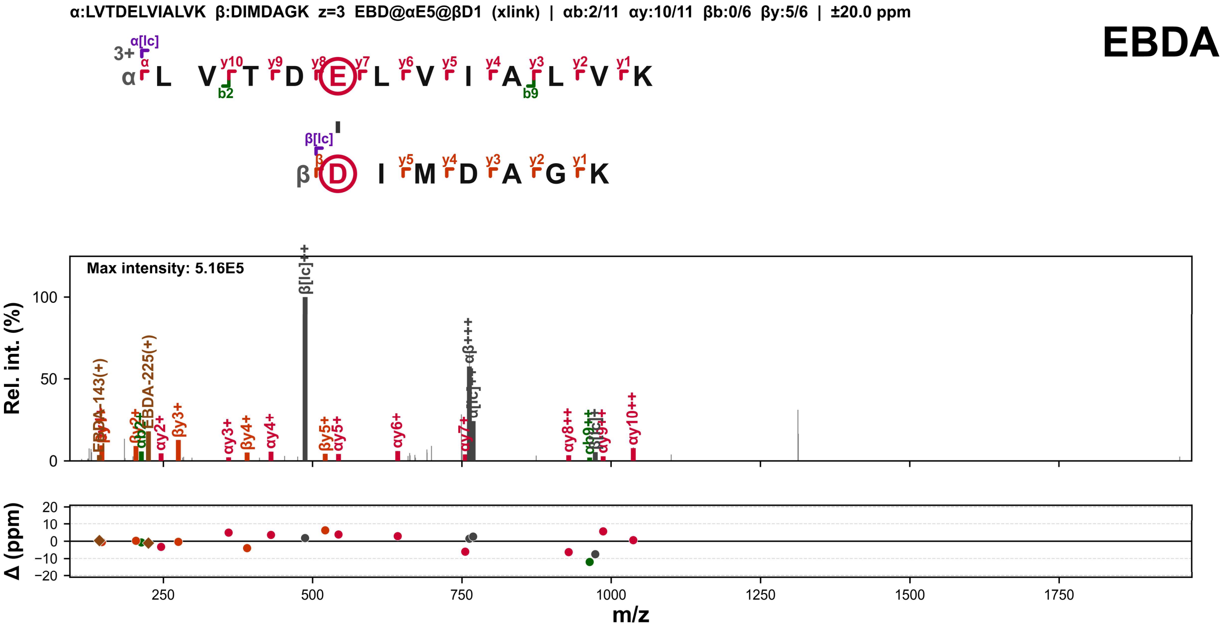


**Figure S2.** Representative photo-cross-link spectra and identifications using DCDS, DCD, or EBDA. Each example consists of three rows: the sequence ladder of the matched peptides (α/β chains, cross-link site and *b*/*y* ion pairs), the $MS^2$ spectrum (*b*/*y* and *b*/*y*[lc/sc] fragments and reporter ions), and the mass error of the fragment ions (Δ, ppm). Spectra were generated automatically with SpectrumDrawer (https://github.com/Tanglab-PKU/SpectrumDrawer) based on pLink3 identifications.

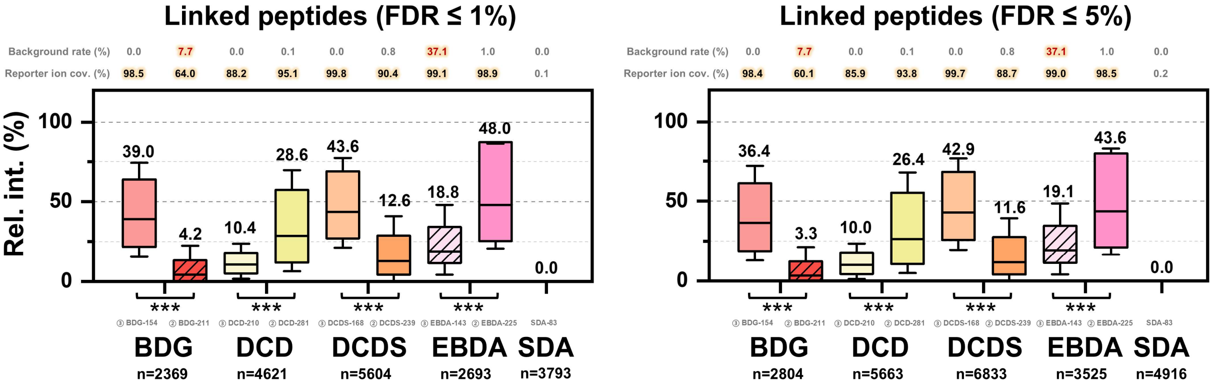


**Figure S3.** Paired comparison of reporter-ion relative intensities across all identified cross-linked spectra. Box plots showing the relative intensities of the characteristic reporter ions in photo-cross-linked *E. coli* lysates at 1% (left) and 5% (right) spectrum-level FDR. All cross-linker-modified PSMs (*n* indicated below each cross-linker) were included to compute the median (horizontal lines and numerical values above boxes) and interquartile range (boxes), with whiskers indicating 1 SD. Background rate (%) in uncross-linked controls and Reporter ion cov. (%) across linked PSMs are shown above each panel, and hatched bars denote high-background ions (BDG-211(+) and EBDA-143(+)). For each homo-bifunctional cross-linker, the two competing pathway ions (BDG-154(+) vs. BDG-211(+), DCD-210(+) vs. DCD-281(+), DCDS-168(+) vs. DCDS-239(+), and EBDA-143(+) vs. EBDA-225(+), as in pathway ③ and ②, respectively) were compared using a two-sided paired *t*-test; asterisks denote Benjamini–Hochberg-adjusted *q* values (*** $q < 0.001$), confirming significant differences between pathways for all four cross-linkers at both FDR thresholds.

**Table S1.** Gas-phase electronic reaction energies for pathways ② and ③ across the diazirine cross-linkers.

| Cross-linker | Pathway ③ product scaffold | Pathway ③: doubly charged arm ion | Pathway ③: singly charged arm ion | Pathway ②: proton transfer |
| --- | --- | --- | --- | --- |
| BDG | [5,6]-fused bicyclic | −34.68 | +25.98 | −50.41 |
| DCD | [6,9]-fused bicyclic | −0.36 | +46.23 | −34.86 |
| DCDS | [6,6]-fused bicyclic | −26.24 | +29.57 | −44.09 |
| EBDA | monocyclic (unfused) | −6.05 | +44.81 | −45.29 |

All values are gas-phase electronic energy changes ($\Delta E$, in kcal/mol) calculated at the r2SCAN-3c composite DFT level (including D4 dispersion and gCP corrections), without zero-point vibrational energy or thermal/entropic contributions. Reaction energies were obtained by subtracting the electronic energy of the isolated precursor(s) from the sum of the electronic energies of the independently optimized products. For pathway ② (proton transfer), a single proton was transferred from the doubly charged bis-oxazolinium (BDG) or bis-oxazinium (DCDS) ion to N-methylacetamide (mimicking a peptide backbone amide acceptor), yielding the singly charged intact-arm ion and protonated N-methylacetamide while keeping the cross-linker skeleton intact.t.

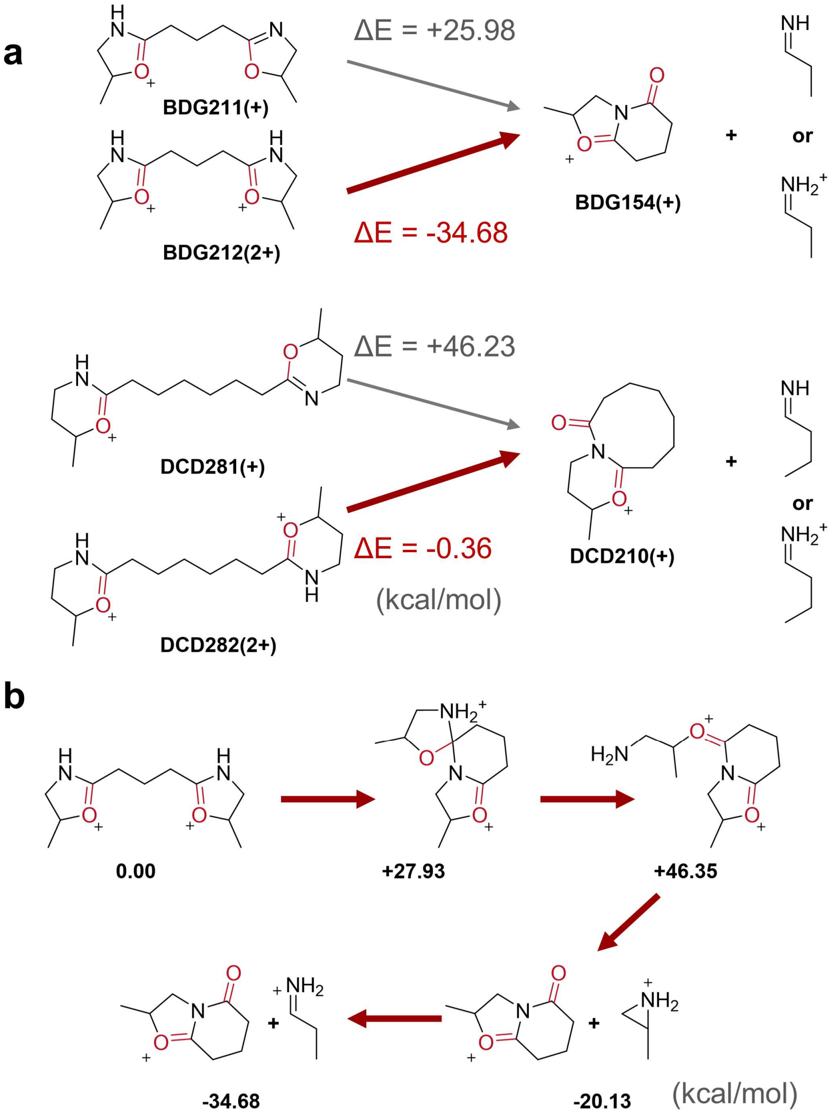


**Figure S4.** DFT calculations of the gas-phase rearrangement pathways. (a) Comparison of gas-phase reaction electronic energies ($\Delta E$, in kcal/mol) for pathway ③ starting from singly charged (BDG-211(+), DCD-281(+); gray arrows) versus doubly charged (BDG-212(2+), DCD-282(2+); red arrows) ions. All energies were computed at the r2SCAN-3c composite DFT level (incorporating D4 dispersion and geometrical counterpoise [gCP] corrections) without zero-point vibrational energy or entropic contributions, with ΔE obtained by subtracting the electronic energy of the precursor from the sum of the electronic energies of the independently optimized products. (b) Calculated gas-phase electronic energy profile (in kcal/mol) for the stepwise rearrangement of doubly charged BDG-212(2+) into the resonance-stabilized [5,6]-bicyclic reporter ion BDG-154(+) via spiro-cyclization, ring-opening to an amide-conjugated acyl-oxonium intermediate, and sequential C–N cleavage and iminium elimination.

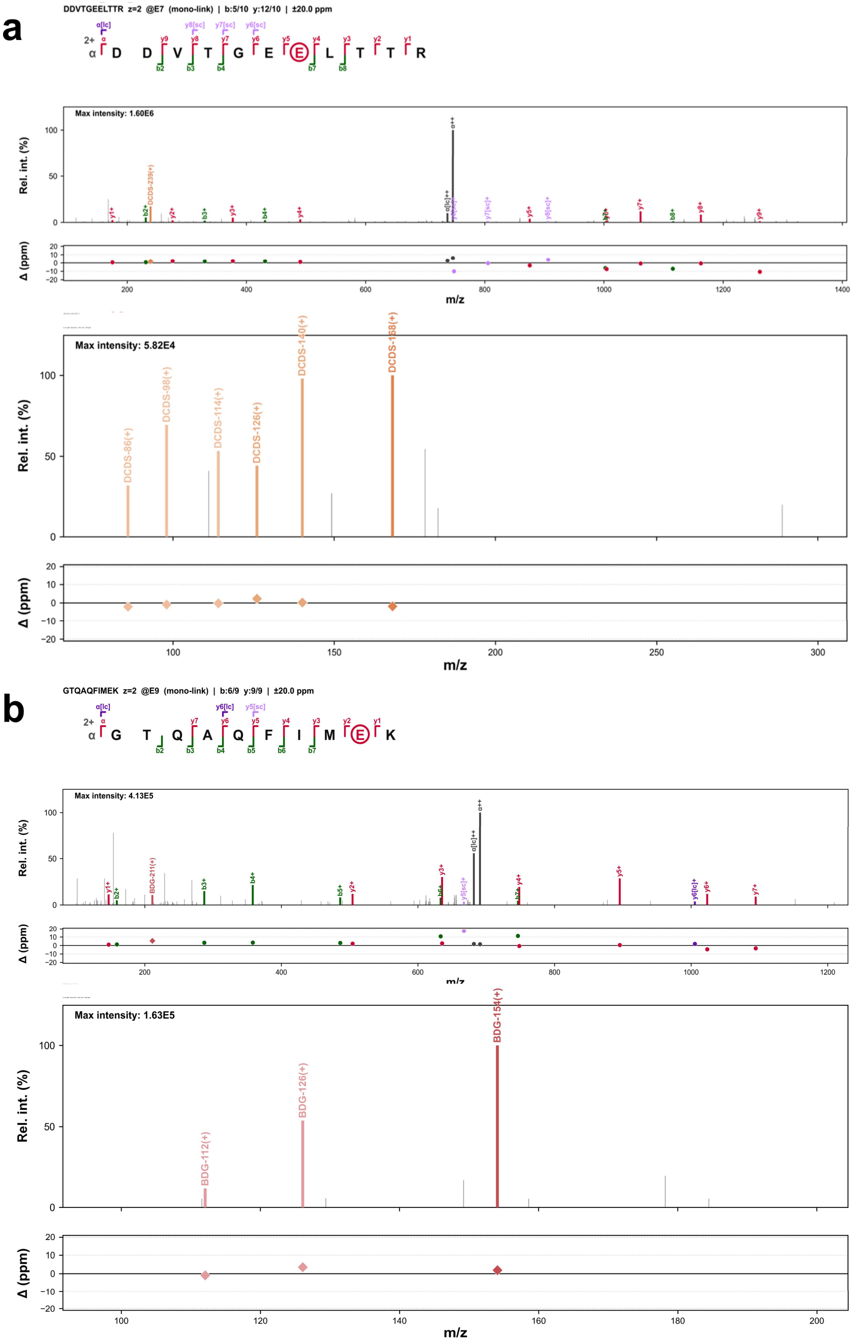

a
DDVTGEELTTR z=2 @E7 (mono-link) | b:5/10 y:12/10 | ±20.0 ppm
α[lc] y8[sc] y7[sc] y6[sc]
2+ α y9 y8 y7 y6 y5 y4 y3 y2 y1
α D D V T G E E L T T R
b2 b3 b4 b7 b8
Max intensity: 1.60E6
Rel. int. (%)
100
50
0
y1+
b2+
DCDS-239(+)
y2+
b3+
y3+
b4+
y4+
α[lc]++
α++
y6[sc]+
y7[sc]+
y5+
y8[sc]+
b7+
y6+
y7+
b8+
y8+
y9+
Δ (ppm)
20
10
0
−10
−20
200 400 600 800 1000 1200 1400
m/z
Max intensity: 5.82E4
Rel. int. (%)
100
50
0
DCDS-86(+)
DCDS-98(+)
DCDS-114(+)
DCDS-126(+)
DCDS-140(+)
DCDS-168(+)
Δ (ppm)
20
10
0
−10
−20
100 150 200 250 300
m/z
b
GTQAQFIMEK z=2 @E9 (mono-link) | b:6/9 y:9/9 | ±20.0 ppm
α[lc] y6[lc] y5[sc]
2+ α y7 y6 y5 y4 y3 y2 y1
α G T Q A Q F I M E K
b2 b3 b4 b5 b6 b7
Max intensity: 4.13E5
Rel. int. (%)
100
50
0
y1+
b2+
BDG-211(+)
b3+
b4+
b5+
y2+
b6+
y3+
y5[sc]+
α[lc]++
α++
b7+
y4+
y5+
y6[lc]+
y6+
y7+
Δ (ppm)
20
10
0
−10
−20
200 400 600 800 1000 1200
m/z
Max intensity: 1.63E5
Rel. int. (%)
100
50
0
BDG-112(+)
BDG-126(+)
BDG-154(+)
Δ (ppm)
20
10
0
−10
−20
100 120 140 160 180 200
m/z

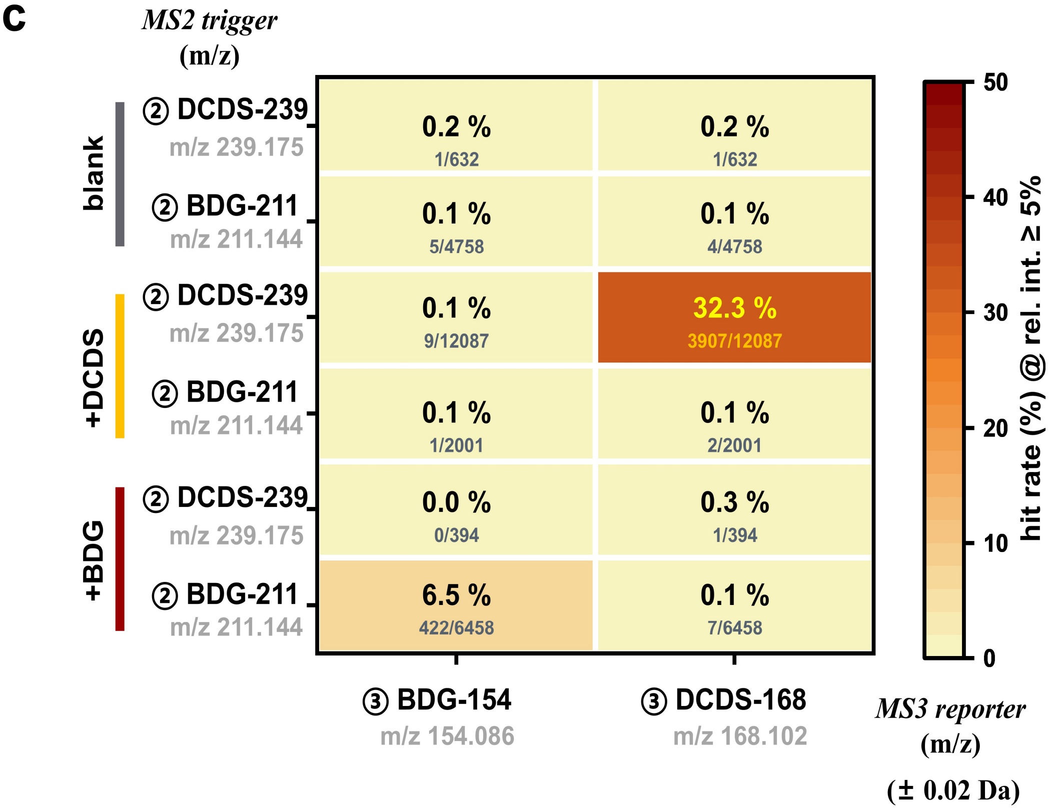


**Figure S5.** Targeted $MS^3$ validation of the sequential fragmentation pathway generating diagnostic reporter ions. (a, b) Representative paired $MS^2$ (upper) and $MS^3$ (lower) spectra for (a) a DCDS-mono-linked peptide (DDVTGEELTTR, modified at Glu7, z = 2+) and (b) a BDG-mono-linked peptide (GTQAQFIMEK, modified at Glu9, z = 2+). Isolation and HCD fragmentation of the intact-arm ions DCDS-239(+) (a) and BDG-211(+) (b) in $MS^3$ selectively generate the cyclized reporter ions DCDS-168(+) and BDG-154(+), respectively, as the dominant base peaks alongside downstream secondary fragments (DCDS-140(+), 126(+), 114(+), 98(+), and 86(+) in a; BDG-126(+) and 112(+) in b). (c) Heatmap showing $MS^3$ detection hit rates (% of triggered $MS^3$ spectra containing the indicated product ion at ≥ 5% relative intensity within a ±0.02 Da mass tolerance; matched/total spectrum counts listed below each percentage) when DCDS-239(+) (*m/z* 239.175) and BDG-211(+) (*m/z* 211.144) were isolated as $MS^2$ trigger ions. DCDS-239(+) selectively yields DCDS-168(+) (*m/z* 168.102; 32.3%) and BDG-211(+) selectively yields BDG-154(+) (*m/z* 154.086; 6.5%) in an orthogonal, cross-linker-specific manner.

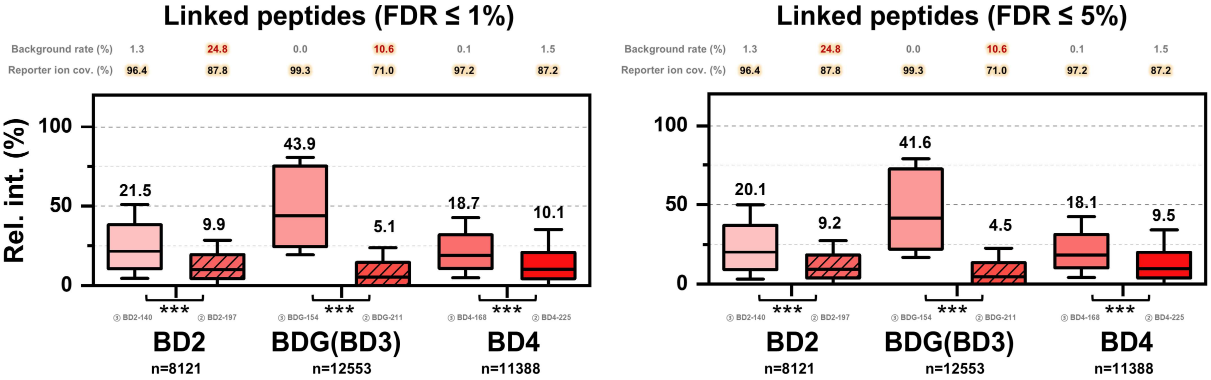


**Figure S6.** Paired comparison of reporter-ion relative intensities across BDG homologs. Box plots showing the relative intensities of the characteristic reporter ions in photo-cross-linked *E. coli* lysates at 1% (left) and 5% (right) spectrum-level FDR. All cross-linker-modified PSMs ($n$ indicated below each homolog) were included to compute the median (horizontal lines and numerical values above boxes) and interquartile range (boxes), with whiskers indicating 1 SD. Background rate (%) in uncross-linked controls and Reporter ion cov. (%) across linked PSMs are listed above each panel, and hatched bars mark high-background ions (BD2-197 and BDG-211). For each homolog, the two competing pathway ions (BD2-140(+) vs. BD2-197(+), BDG-154(+) vs. BDG-211(+), and BD4-168(+) vs. BD4-225(+)) were compared using a two-sided paired $t$-test; asterisks denote Benjamini–Hochberg-adjusted $q$ values (*** $q < 0.001$), demonstrating statistically significant differences between the two pathways for all three homologs at both FDR thresholds.

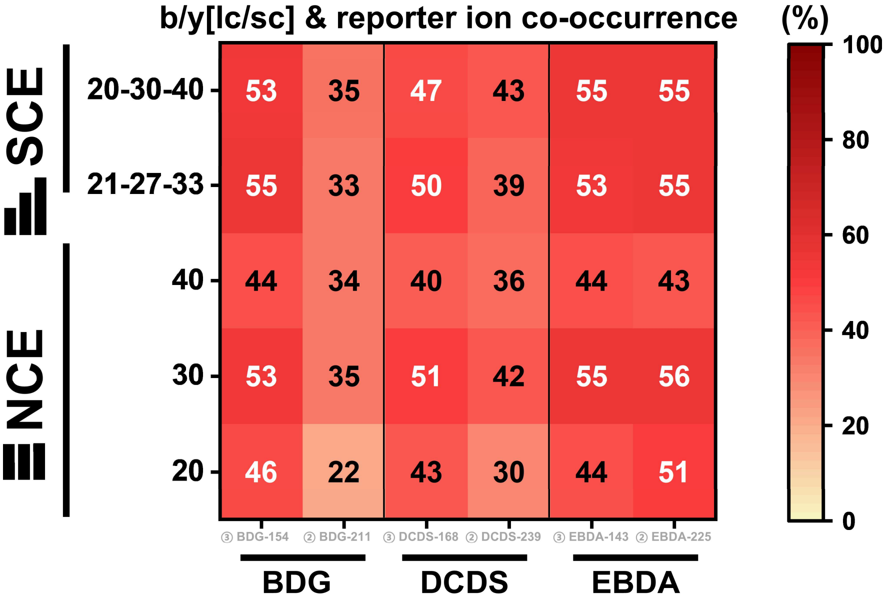



**Figure S7.** Co-occurrence of backbone *b*/*y*[lc/sc] ions and diagnostic reporter ions under different HCD conditions. Heatmap showing the percentage of cross-linked $MS^2$ spectra (mono-links, loop-links, and cross-links combined at 5% spectrum-level FDR) that simultaneously contain at least one matched *b*/*y*[lc/sc] fragment ion and the indicated pathway ③ or pathway ② reporter ion (BDG-154(+), BDG-211(+), DCDS-168(+), DCDS-239(+), EBDA-143(+), and EBDA-225(+)).

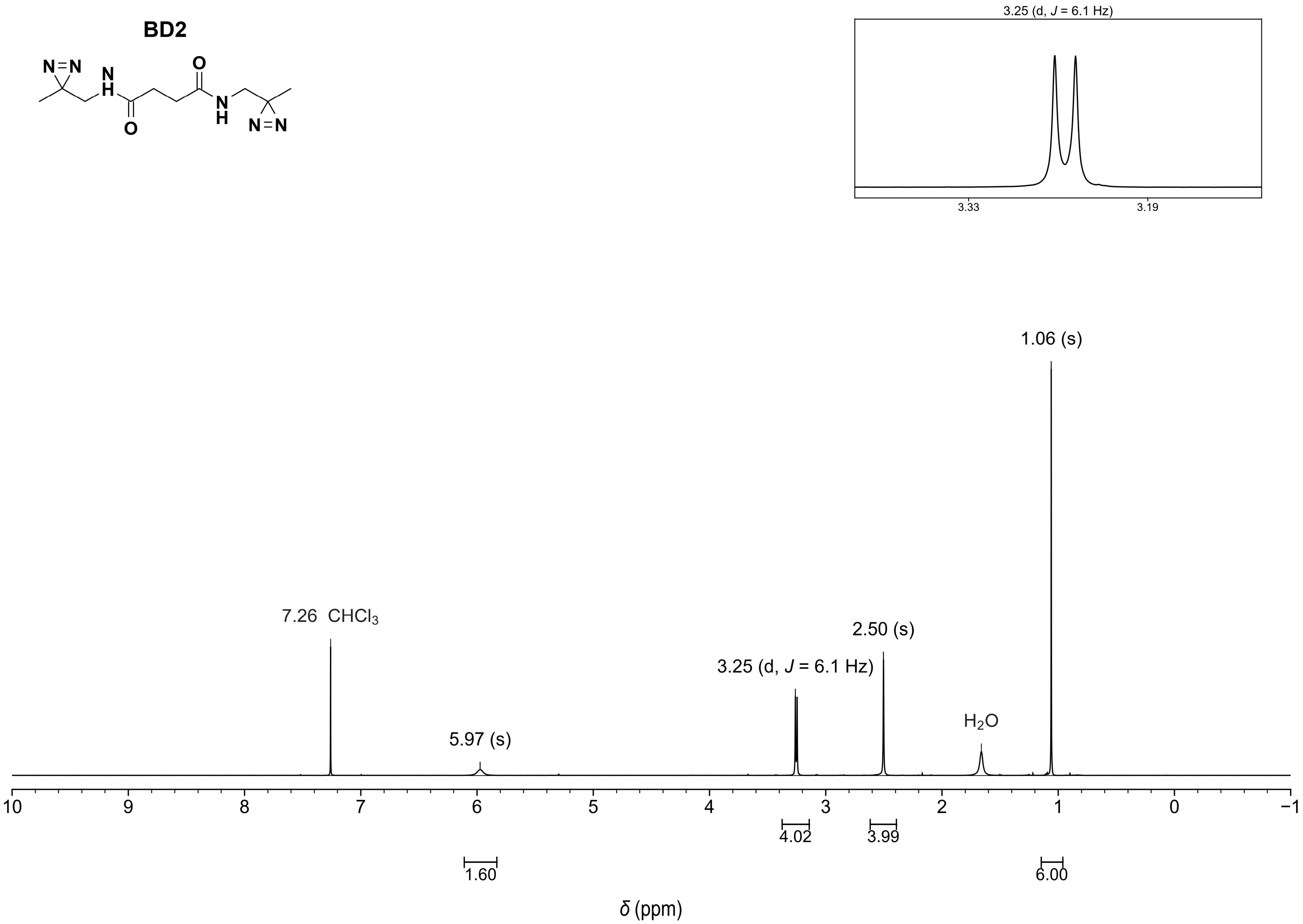


**Figure S8.** $^1H$ NMR spectrum (400 MHz, $CDCl_3$) of BD2 ($N^1$,$N^4$-bis((3-methyl-$^3H$-diazirin-3-yl)methyl)succinamide).

**BD2**

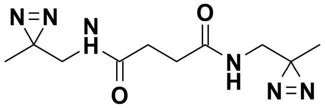


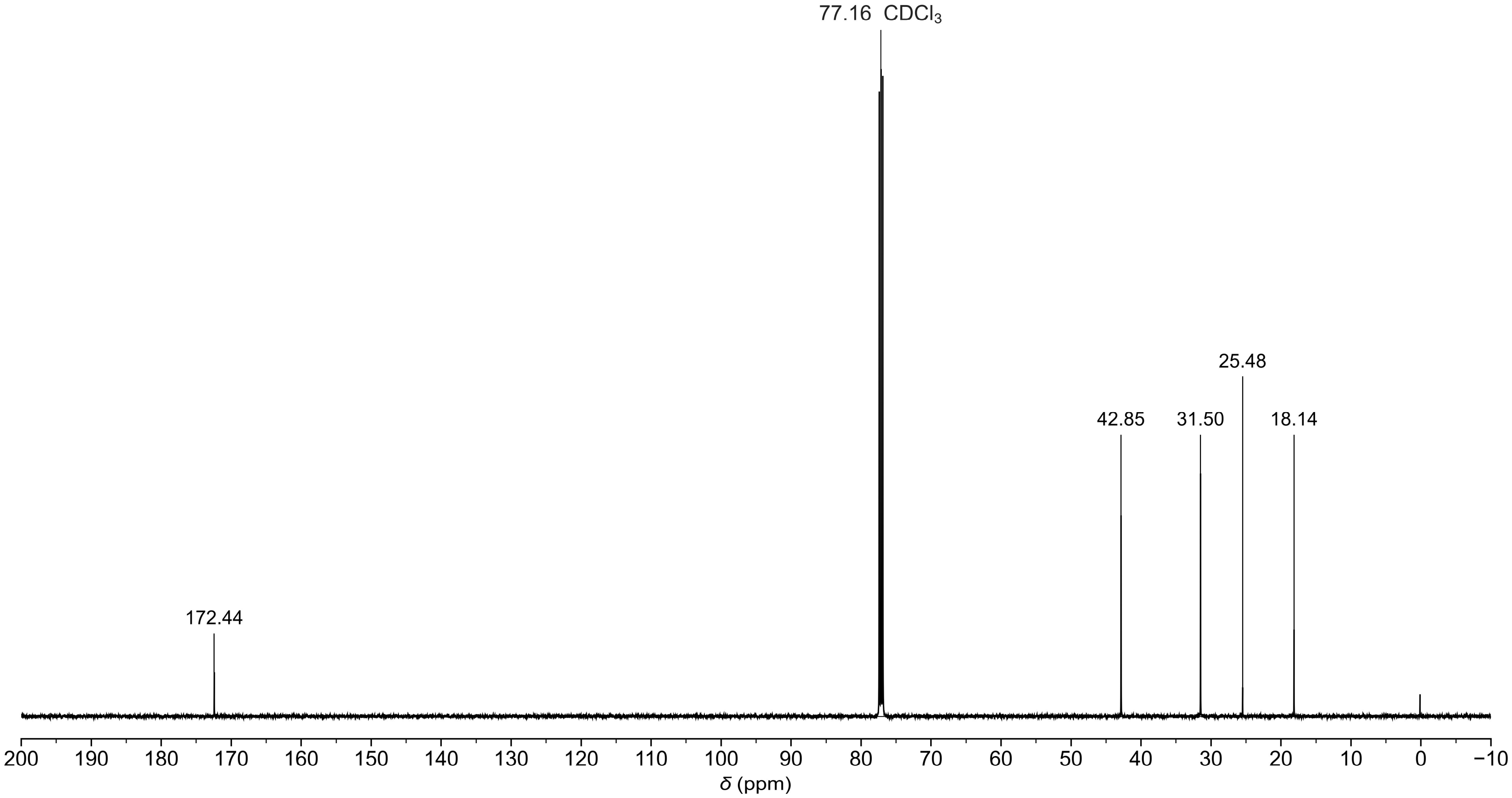


**Figure S9.** $^{13}C$ NMR spectrum (125 MHz, $CDCl_3$) of BD2 ($N^1$,$N^4$-bis((3-methyl-$^3H$-diazirin-3-yl)methyl)succinamide).

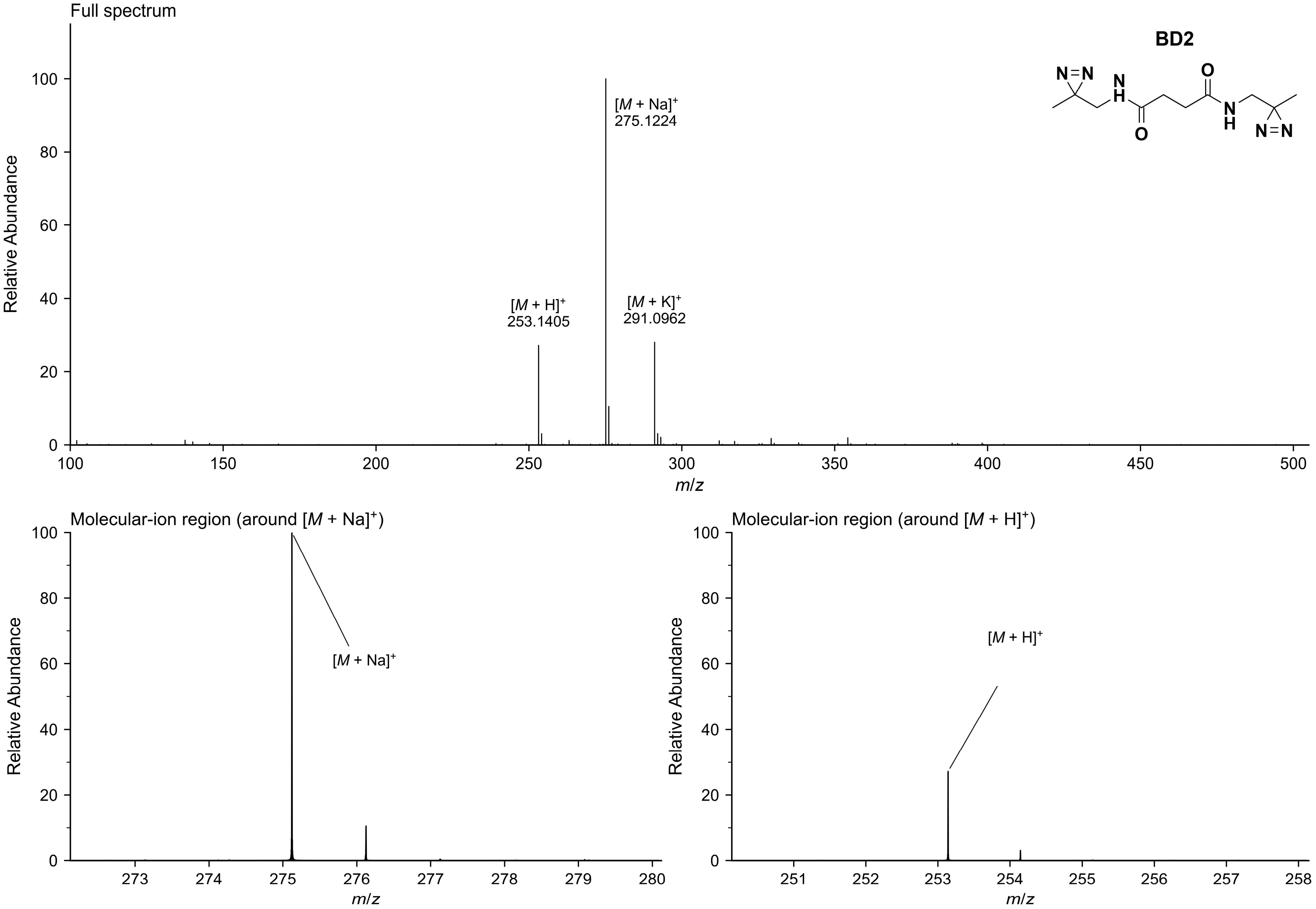


**Figure S10.** HRMS (ESI-FTMS) of BD2 ($N^1$,$N^4$-bis((3-methyl-$^3H$-diazirin-3-yl)methyl)succinamide): *m/z* $[M + Na]^+$ calcd for $C_{10}H_{16}N_6O_2Na$ 275.1227, found 275.1224; $[M + H]^+$ calcd for $C_{10}H_{17}N_6O_2$ 253.1408, found 253.1405; $[M + K]^+$ calcd for $C_{10}H_{16}N_6O_2K$ 291.0966, found 291.0962.

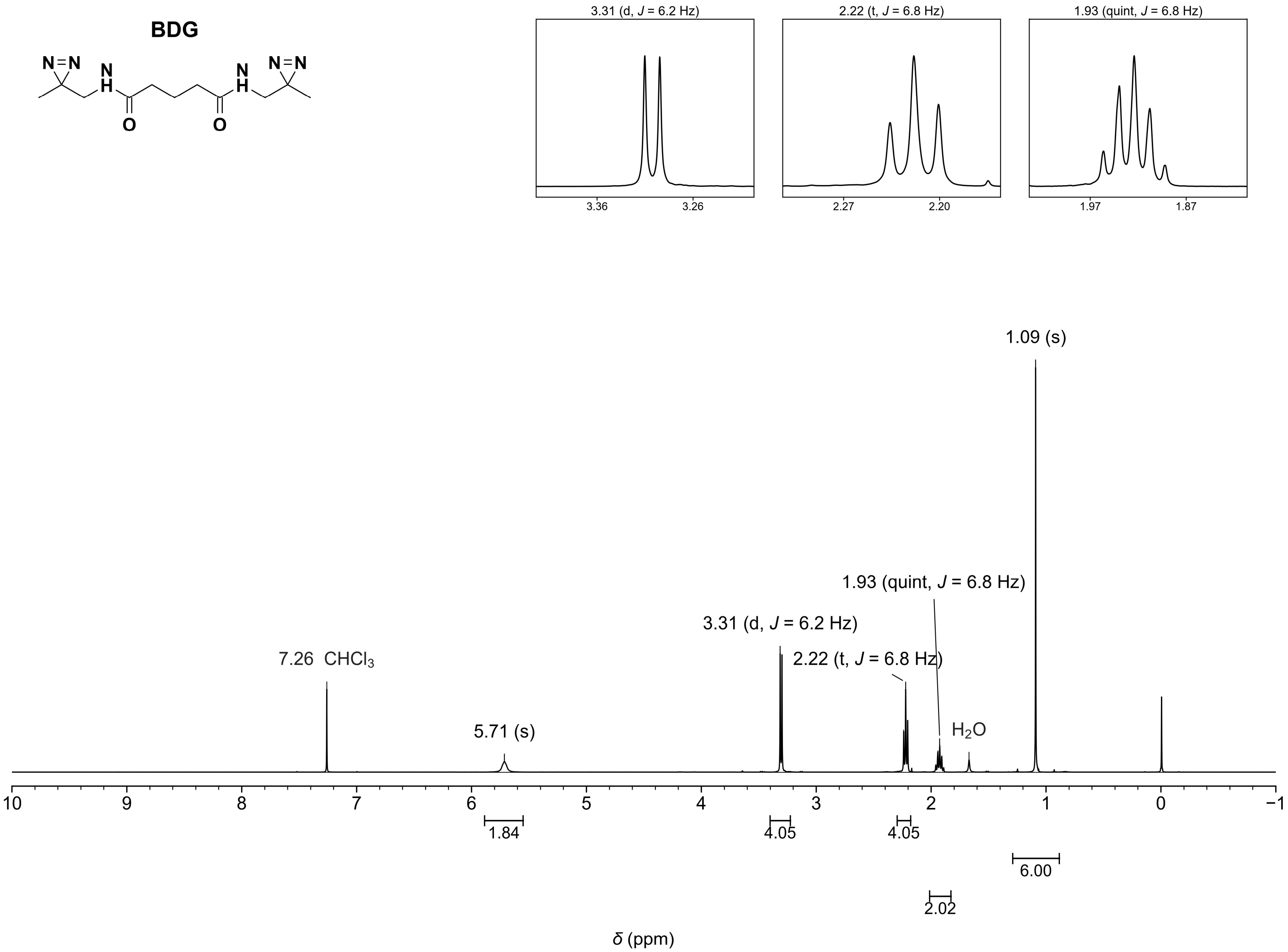


**Figure S11.** $^1H$ NMR spectrum (400 MHz, $CDCl_3$) of BDG ($N^1$,$N^5$-bis((3-methyl-$^3H$-diazirin-3-yl)methyl)glutaramide).

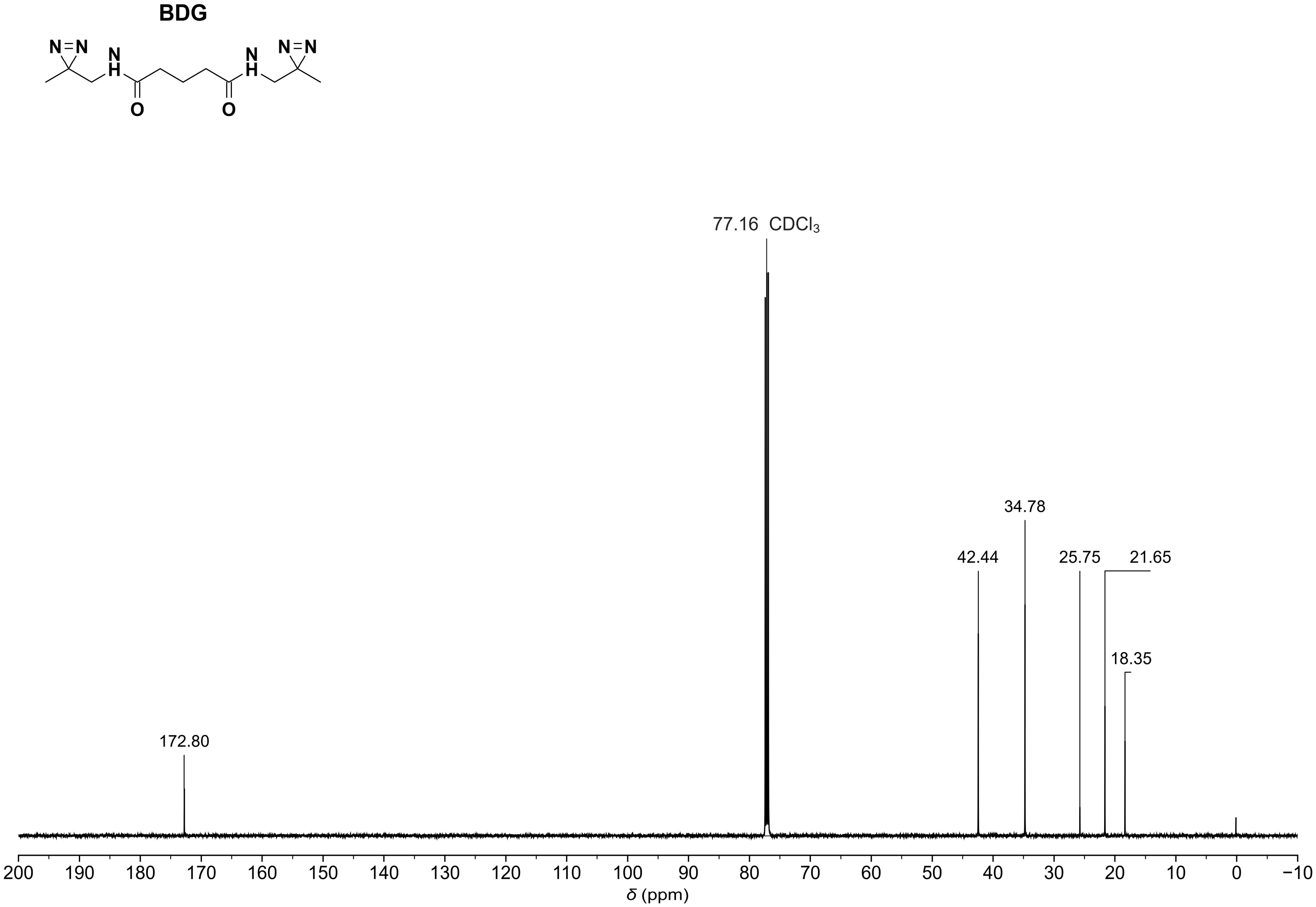


**Figure S12.** $^{13}C$ NMR spectrum (125 MHz, $CDCl_3$) of BDG ($N^1$,$N^5$-bis((3-methyl-$^3H$-diazirin-3-yl)methyl)glutaramide).

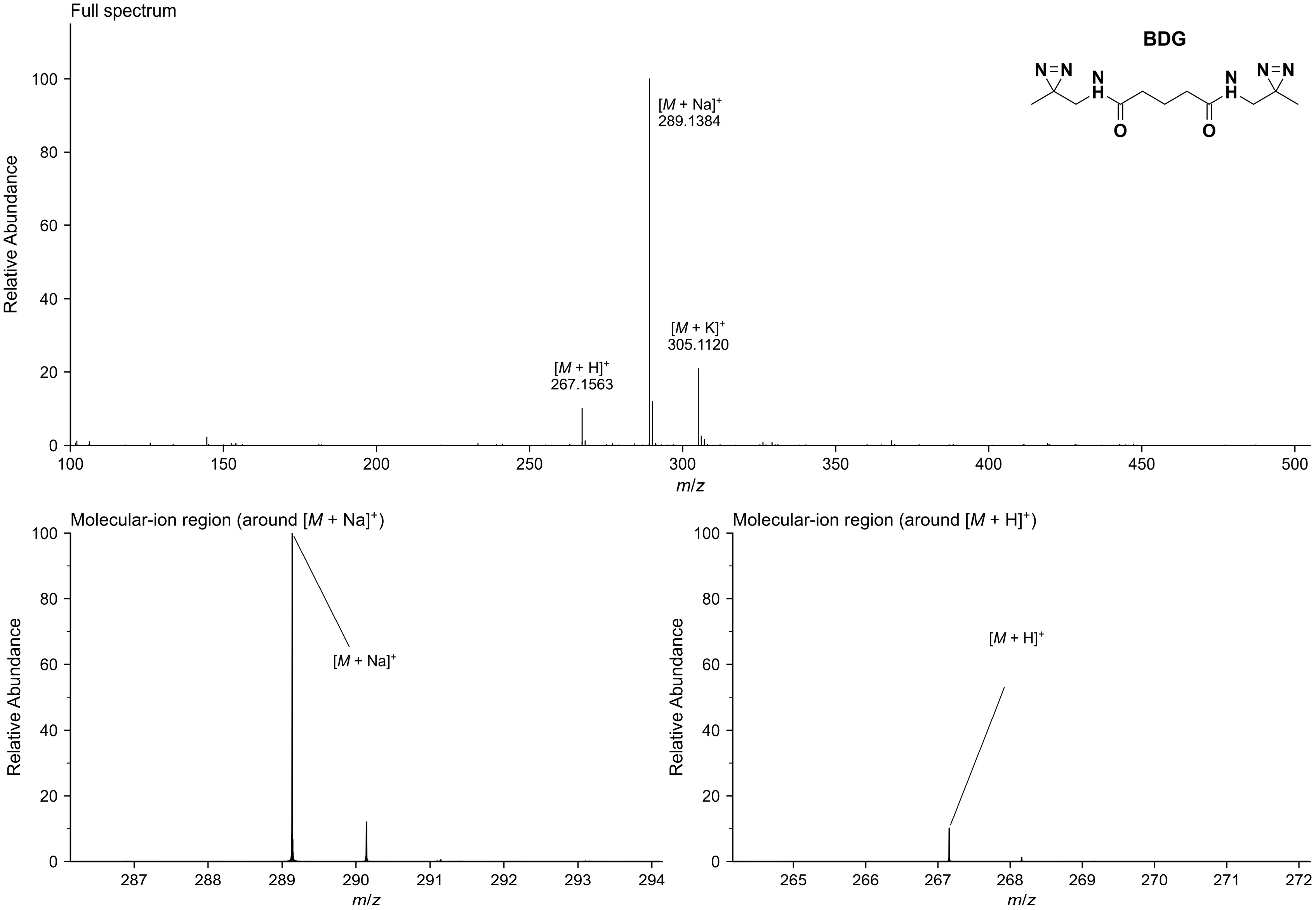


**Figure S13.** HRMS (ESI-FTMS) of BDG ($N^1$,$N^5$-bis((3-methyl-$^3H$-diazirin-3-yl)methyl)glutaramide): *m/z* $[M + Na]^+$ calcd for $C_{11}H_{18}N_6O_2Na$ 289.1383, found 289.1384; $[M + H]^+$ calcd for $C_{11}H_{19}N_6O_2$ 267.1564, found 267.1563; $[M + K]^+$ calcd for $C_{11}H_{18}N_6O_2K$ 305.1123, found 305.1120.

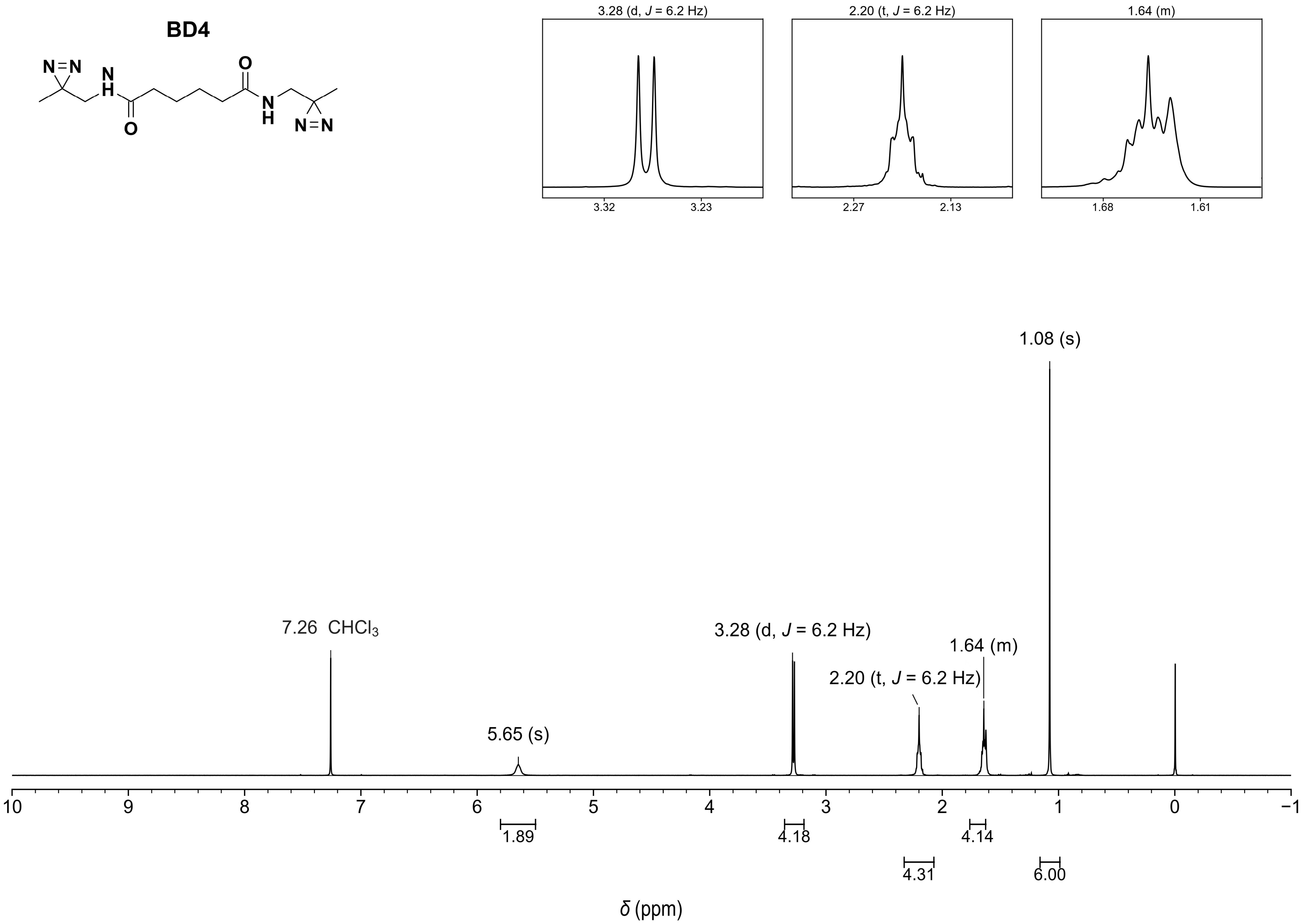


**Figure S14.** $^1H$ NMR spectrum (400 MHz, $CDCl_3$) of BD4 ($N^1$,$N^6$-bis((3-methyl-$^3H$-diazirin-3-yl)methyl)adipamide).

**BD4**

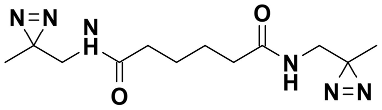


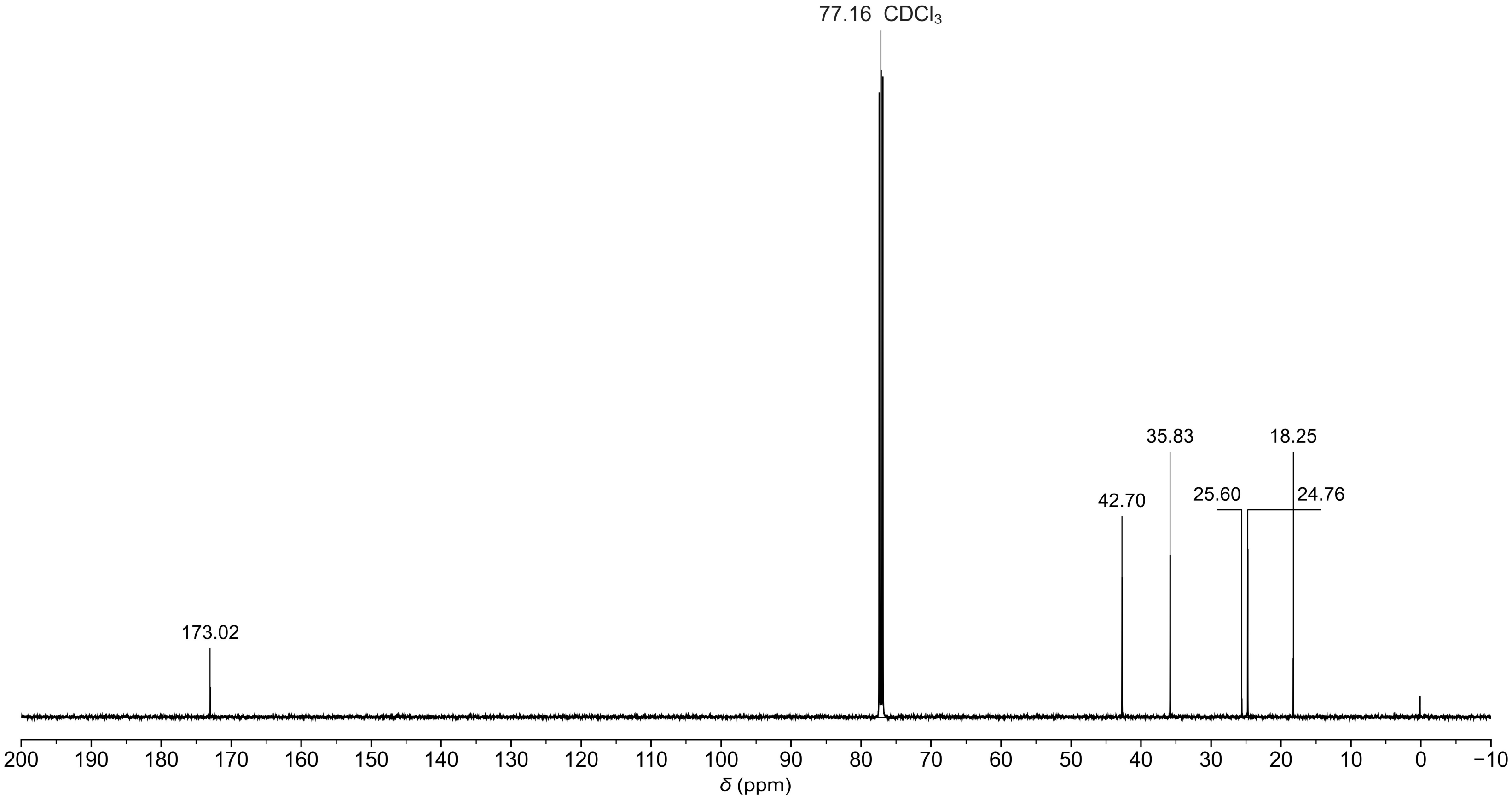


**Figure S15.** $^{13}C$ NMR spectrum (125 MHz, $CDCl_3$) of BD4 ($N^1$,$N^6$-bis((3-methyl-$^3H$-diazirin-3-yl)methyl)adipamide).

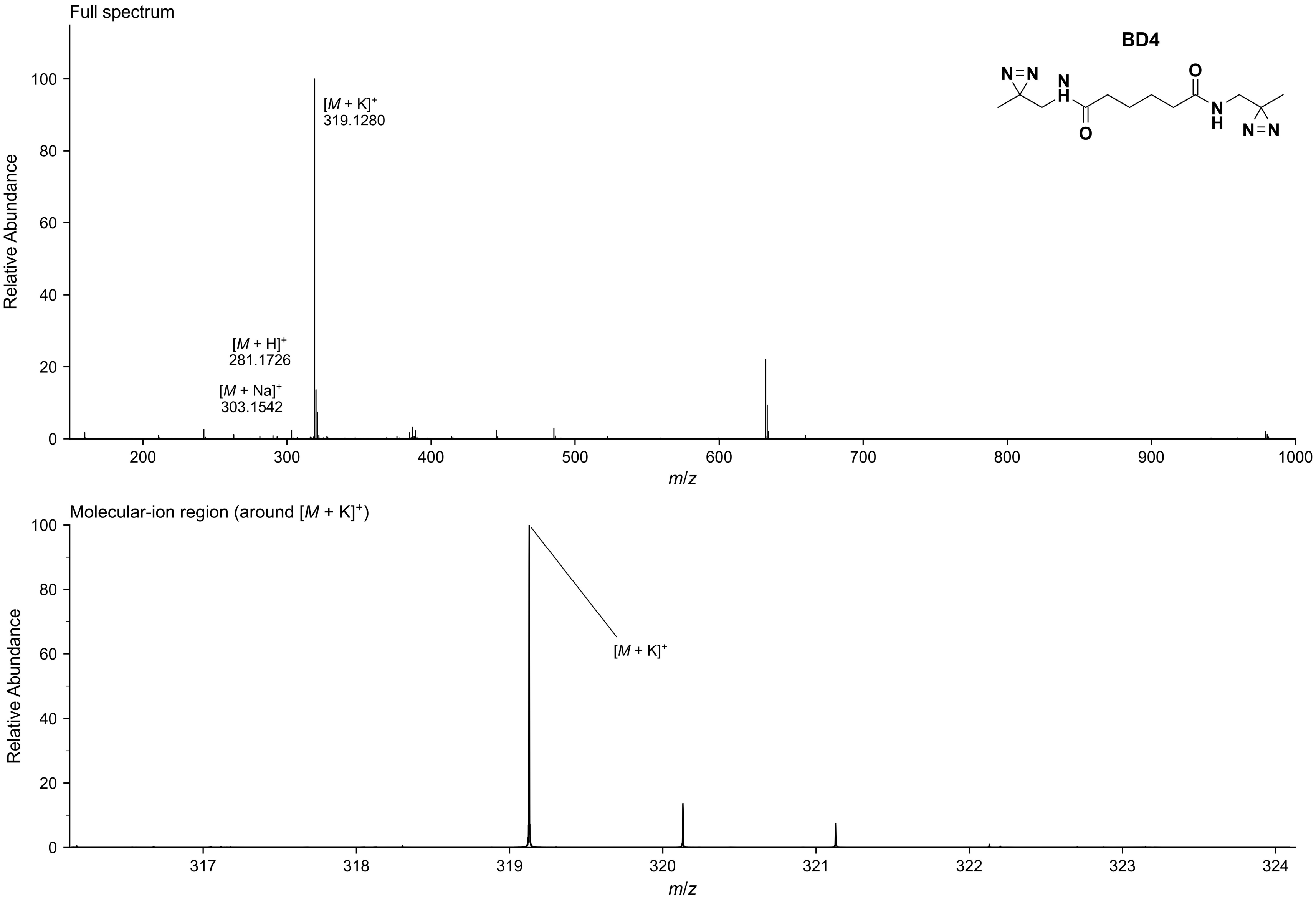


**Figure S16.** HRMS (ESI-FTMS) of BD4 ($N^1$,$N^6$-bis((3-methyl-$^3H$-diazirin-3-yl)methyl)adipamide): *m/z* $[M + K]^+$ calcd for $C_{12}H_{20}N_6O_2K$ 319.1279, found 319.1280; $[M + Na]^+$ calcd for $C_{12}H_{20}N_6O_2Na$ 303.1540, found 303.1542; $[M + H]^+$ calcd for $C_{12}H_{21}N_6O_2$ 281.1721, found 281.1726.

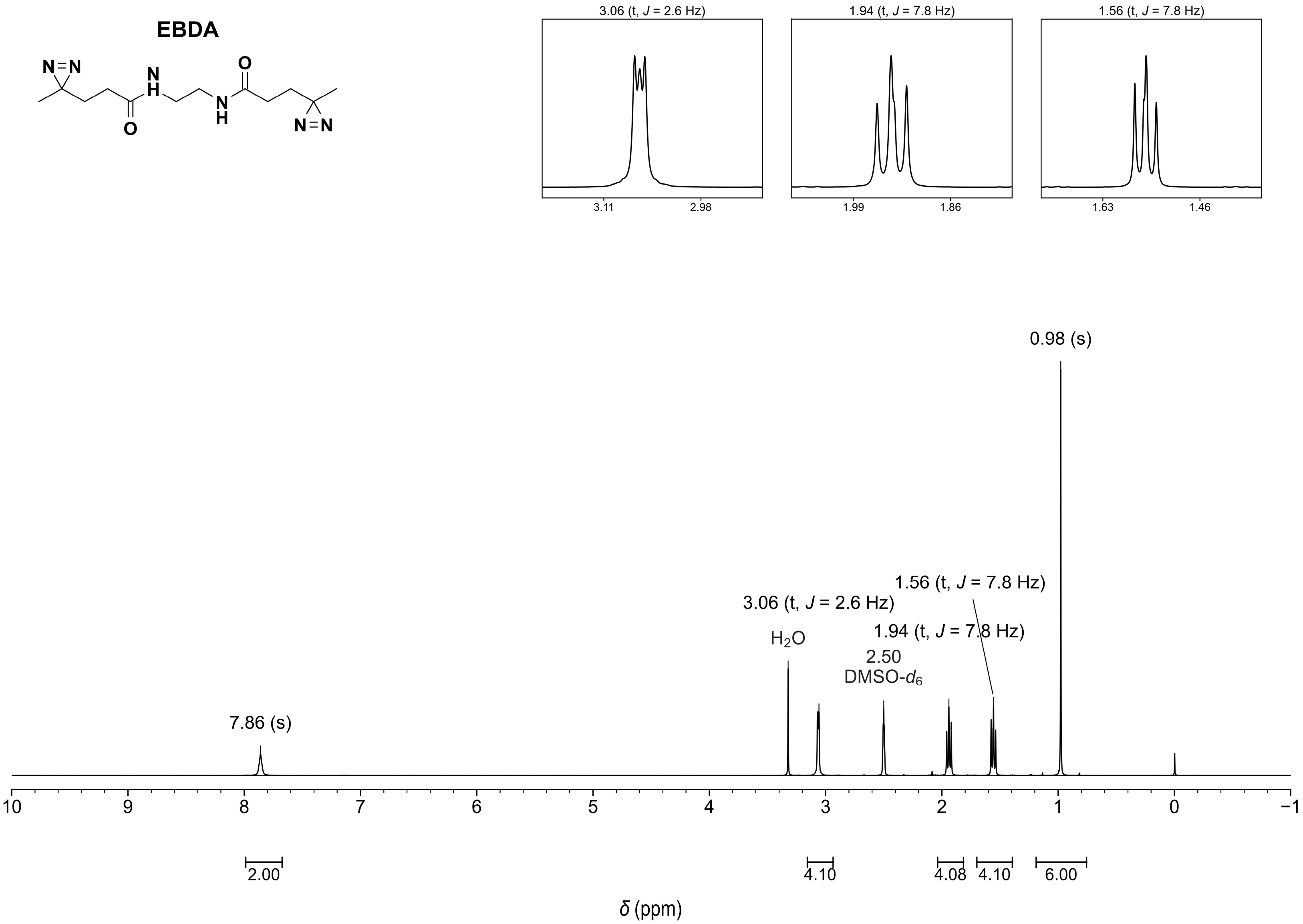


**Figure S17.** $^1H$ NMR spectrum (400 MHz, DMSO-$d_6$) of EBDA (*N*,*N*′-(ethane-1,2-diyl)bis(3-(3-methyl-$^3H$-diazirin-3-yl)propanamide)).

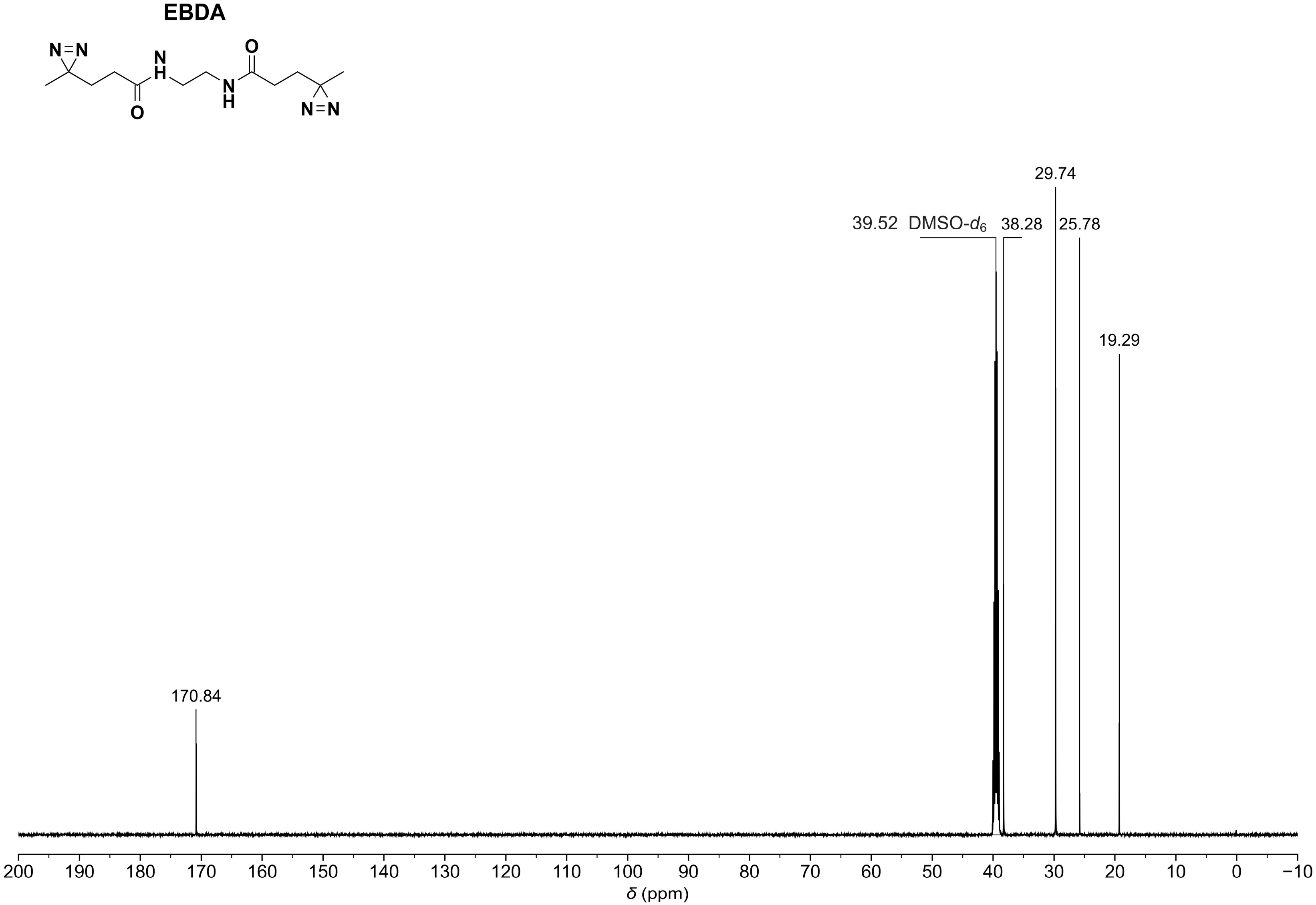


**Figure S18.** $^{13}C$ NMR spectrum (125 MHz, DMSO-$d_6$) of EBDA (*N*,*N*′-(ethane-1,2-diyl)bis(3-(3-methyl-$^3H$-diazirin-3-yl)propanamide)).

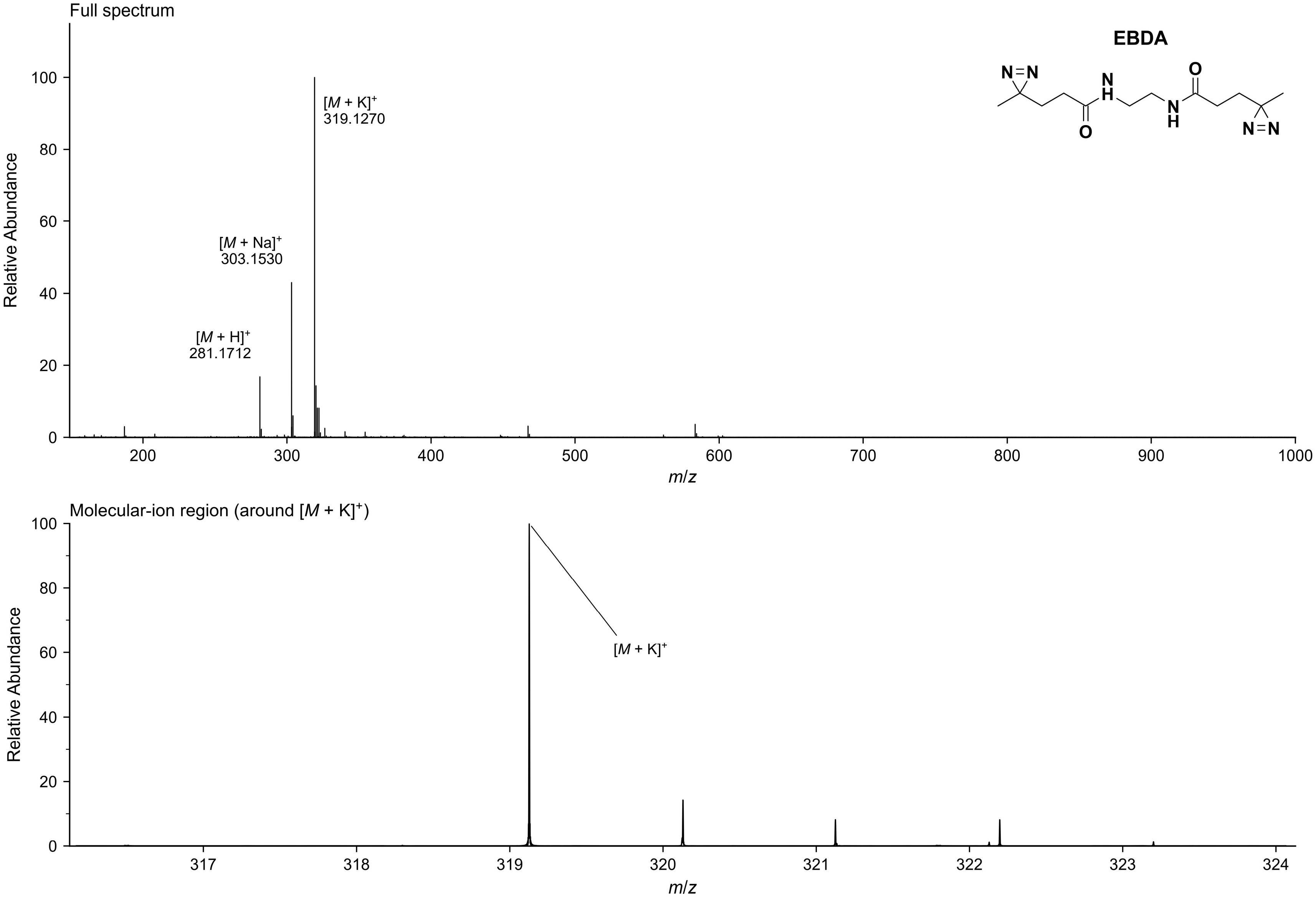


**Figure S19.** HRMS (ESI-FTMS) of EBDA (*N,N′*-(ethane-1,2-diyl)bis(3-(3-methyl-$^3H$-diazirin-3-yl)propanamide)): *m/z* $[M + K]^+$ calcd for $C_{12}H_{20}N_6O_2K$ 319.1279, found 319.1270; $[M + Na]^+$ calcd for $C_{12}H_{20}N_6O_2Na$ 303.1540, found 303.1530; $[M + H]^+$ calcd for $C_{12}H_{21}N_6O_2$ 281.1721, found 281.1712.

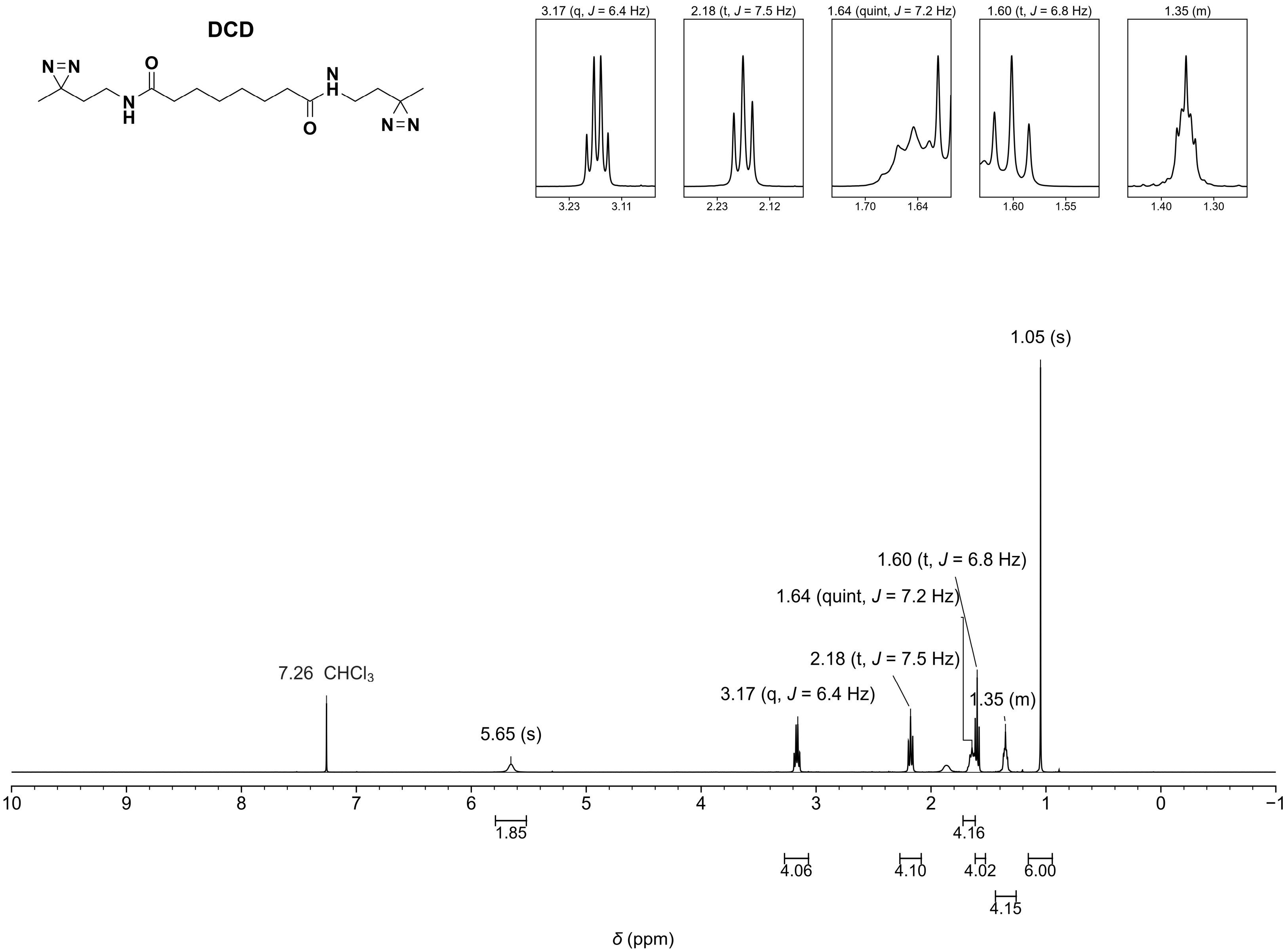


**Figure S20.** $^1H$ NMR spectrum (400 MHz, $CDCl_3$) of DCD ($N^1$,$N^8$-bis(2-(3-methyl-$^3H$-diazirin-3-yl)ethyl)octanediamide).

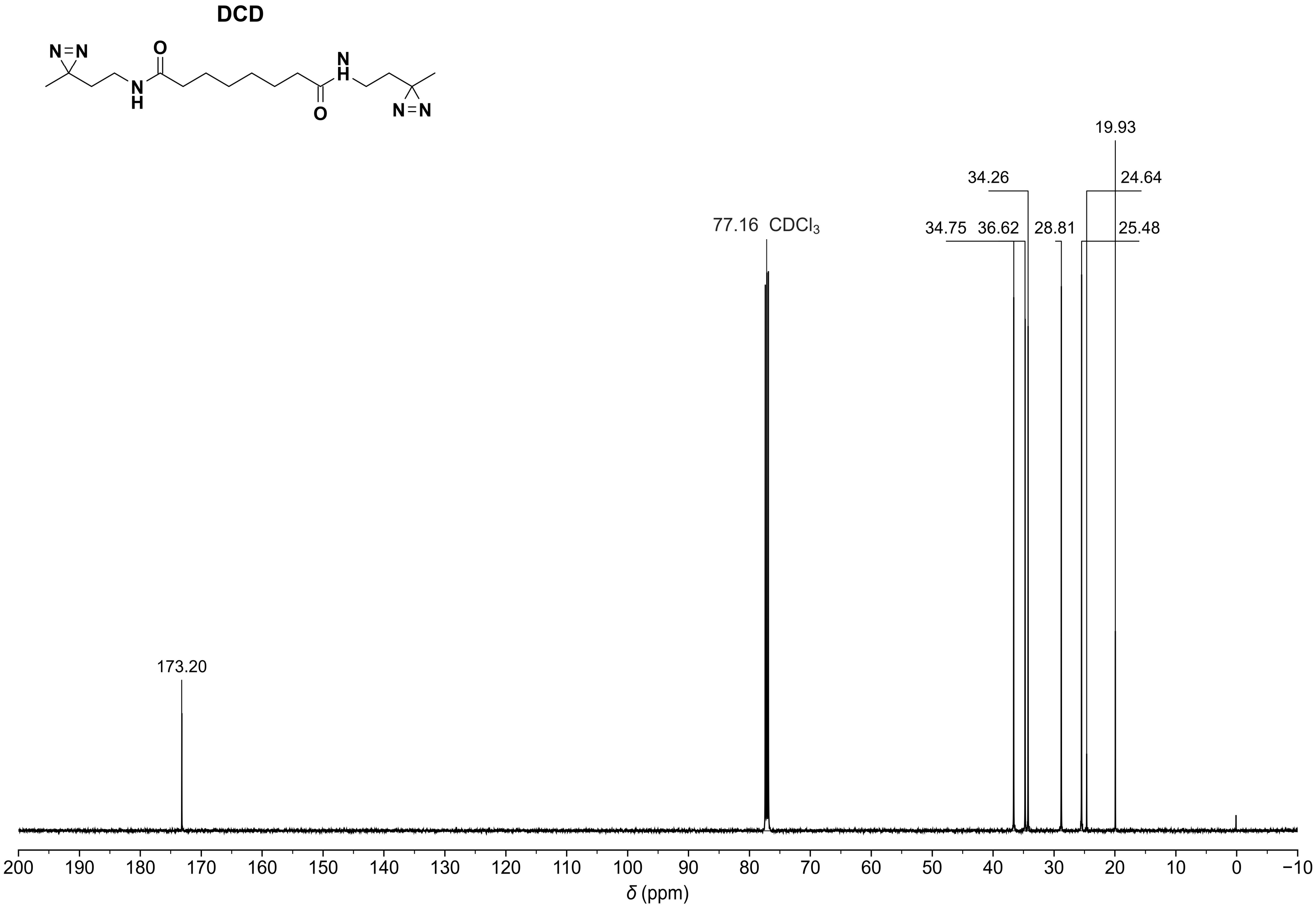


**Figure S21.** $^{13}C$ NMR spectrum (125 MHz, $CDCl_3$) of DCD ($N^1$,$N^8$-bis(2-(3-methyl-$^3H$-diazirin-3-yl)ethyl)octanediamide).

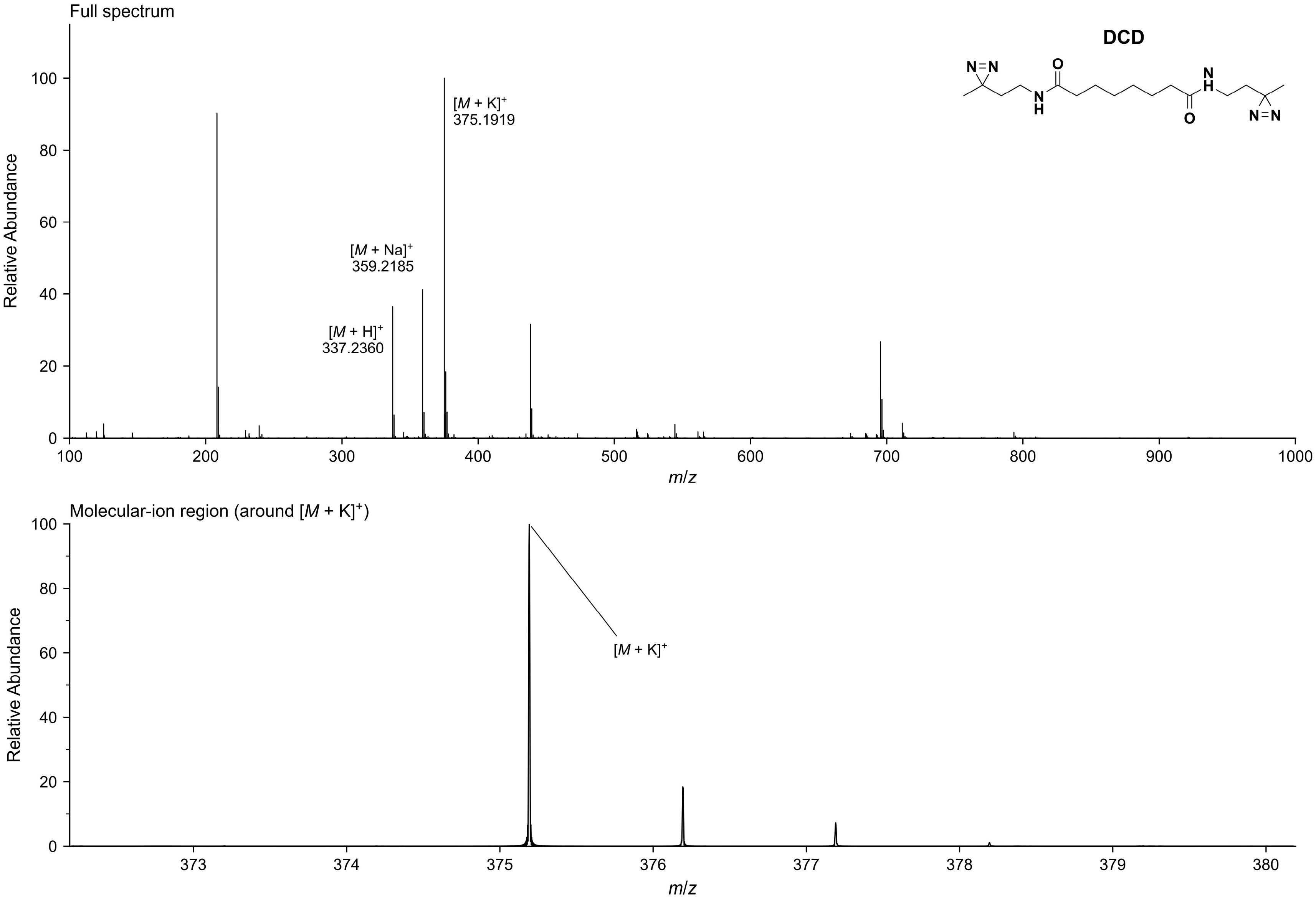



**Figure S22.** HRMS (ESI-FTMS) of DCD ($N^1$,$N^8$-bis(2-(3-methyl-$^3H$-diazirin-3-yl)ethyl)octanediamide): *m/z* $[M + K]^+$ calcd for $C_{16}H_{28}N_6O_2K$ 375.1905, found 375.1919; $[M + Na]^+$ calcd for $C_{16}H_{28}N_6O_2Na$ 359.2166, found 359.2185; $[M + H]^+$ calcd for $C_{16}H_{29}N_6O_2$ 337.2347, found 337.2360.

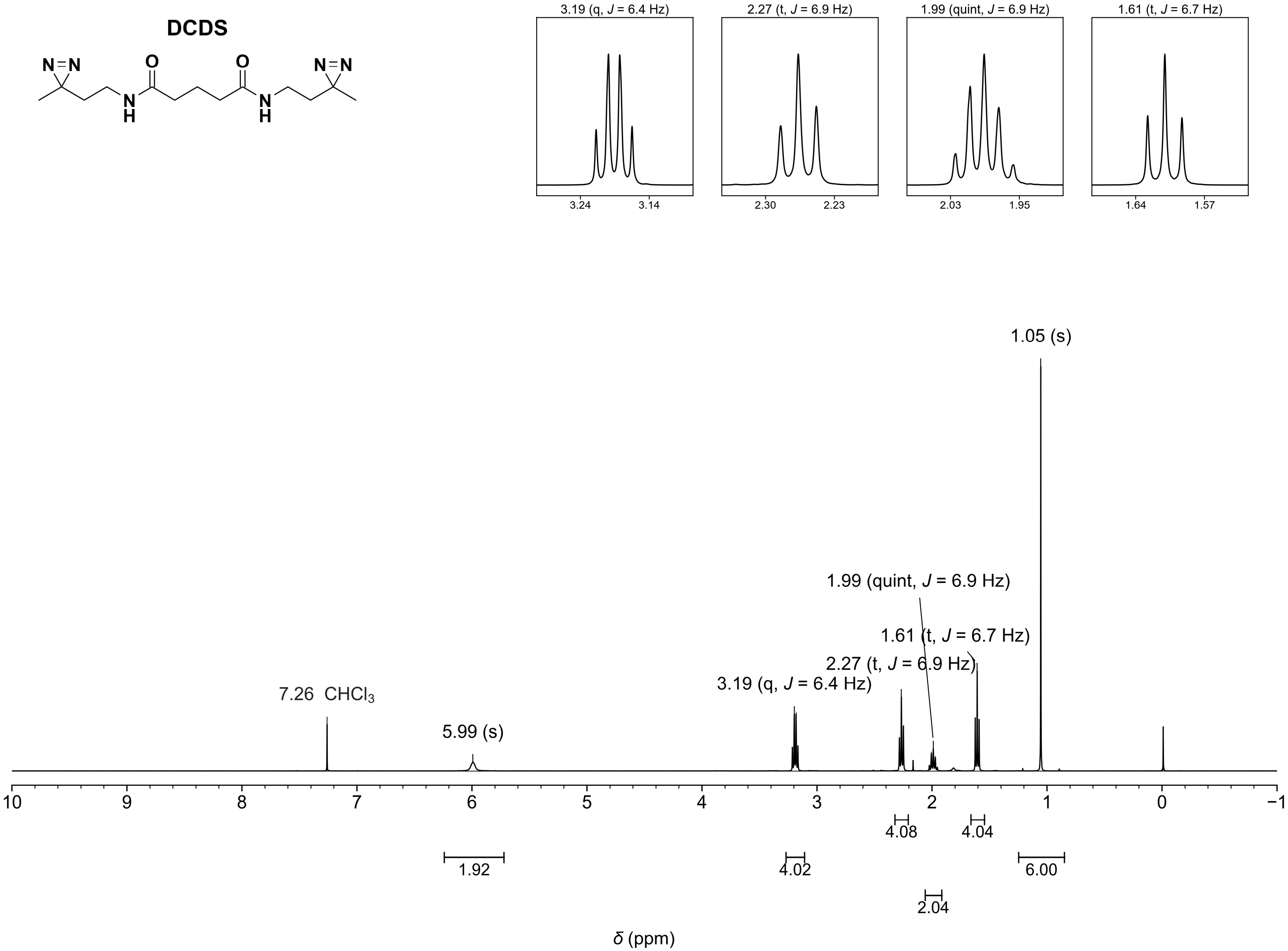


**Figure S23.** $^1H$ NMR spectrum (400 MHz, $CDCl_3$) of DCDS ($N^1$,$N^5$-bis(2-(3-methyl-$^3H$-diazirin-3-yl)ethyl)glutaramide).

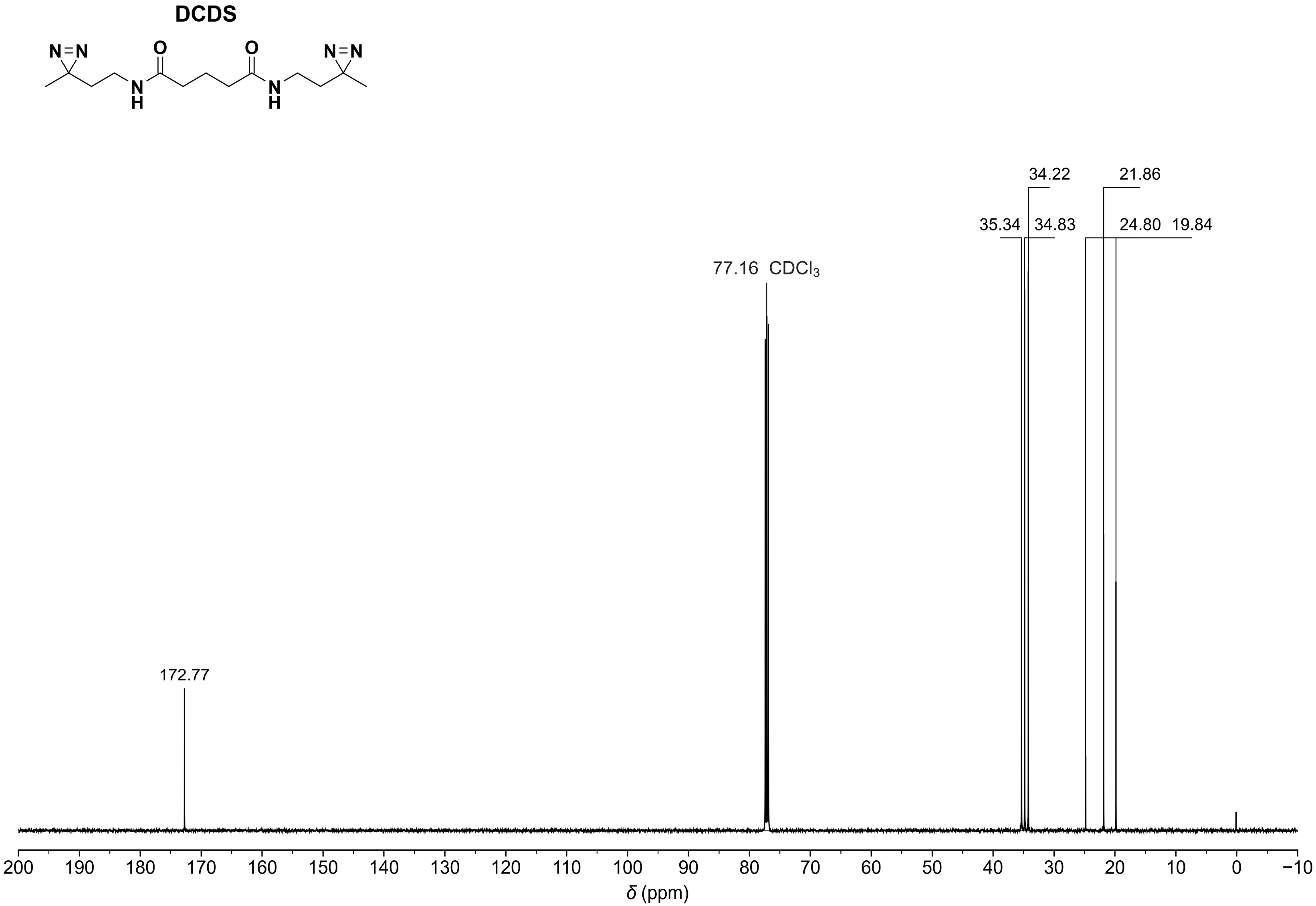


**Figure S24.** $^{13}C$ NMR spectrum (125 MHz, $CDCl_3$) of DCDS ($N^1$,$N^5$-bis(2-(3-methyl-$^3H$-diazirin-3-yl)ethyl)glutaramide).

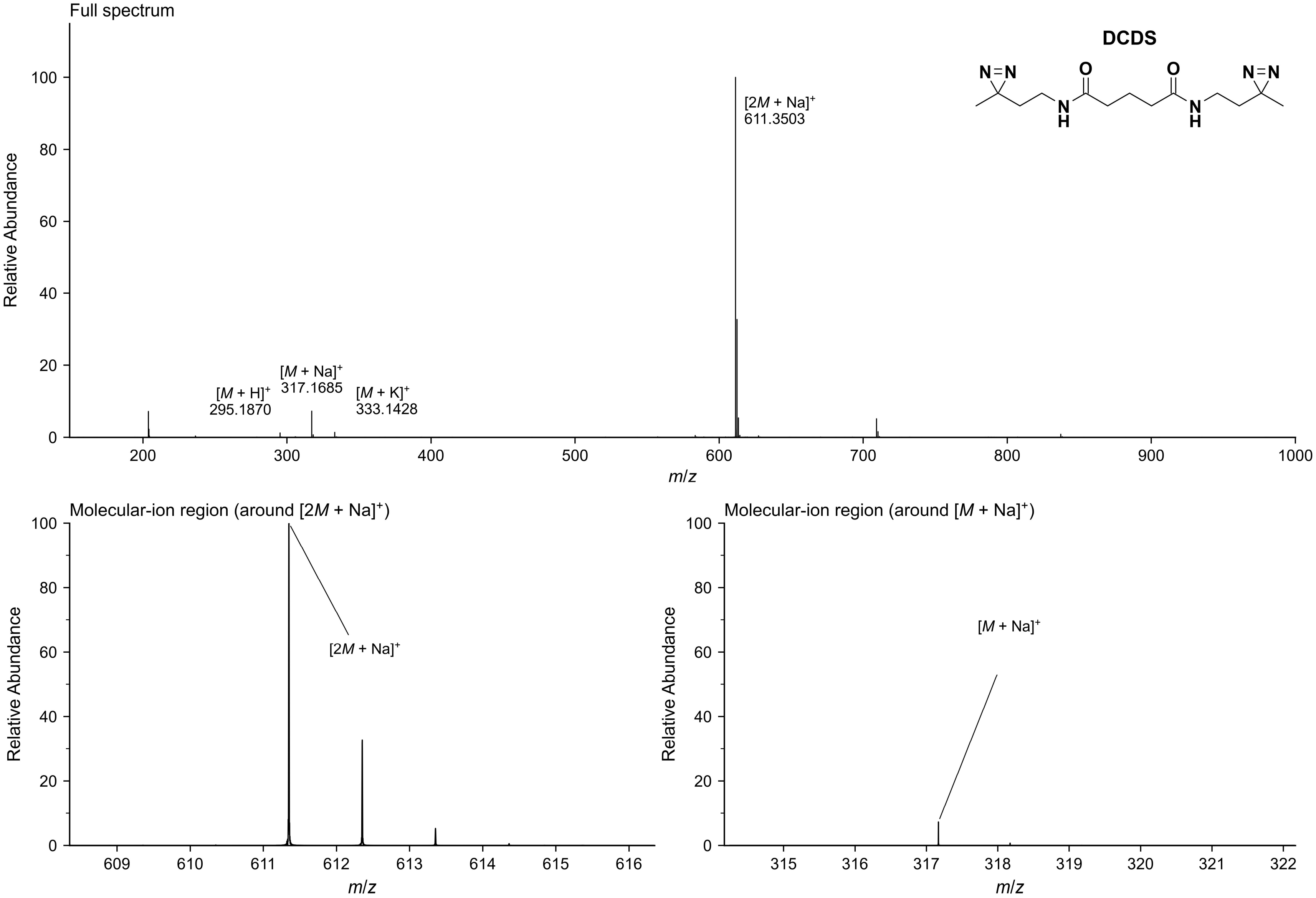


**Figure S25.** HRMS (ESI-FTMS) of DCDS ($N^1$,$N^5$-bis(2-(3-methyl-$^3H$-diazirin-3-yl)ethyl)glutaramide): *m/z* $[2M + Na]^+$ calcd for $C_{26}H_{44}N_{12}O_4Na$ 611.3501, found 611.3503; $[M + Na]^+$ calcd for $C_{13}H_{22}N_6O_2Na$ 317.1696, found 317.1685; $[M + K]^+$ calcd for $C_{13}H_{22}N_6O_2K$ 333.1436, found 333.1428; $[M + H]^+$ calcd for $C_{13}H_{23}N_6O_2$ 295.1877, found 295.1870.
